# Contrasting microbiome histories reveal distinct microbiome and host epigenetic development in the wood mouse

**DOI:** 10.64898/2026.12.18.775118

**Authors:** Sarah E Wolf, Rowan E Bancroft, Josh Richards, Tom J Little, Amy B. Pedersen, Amy R Sweeny

## Abstract

A microbiome’s past may shape not only how it develops, but also how its host ages. We investigated this possibility in two closely related colonies of wood mice (*Apodemus sylvaticus*) with contrasting microbial histories: Wild-like mice that retain wild-associated gut communities in captivity, whereas Lab-like mice which were established through caesarean rederivation and fostering by conventional laboratory mice (*Mus musculus domesticus*). We assessed gut microbiomes, DNA methylation (DNAm), and epigenetic ageing at weaning and older adults (11 months) in 45 mice. Despite increasing overlap in their core microbiomes, the colonies maintained distinct community compositions. Shannon diversity increased in Wild-like mice, and phylogenetic diversity increased in both colonies over time. Although average epigenetic-ageing rates were comparable, Wild-like mice showed nearly twice the variability in individual ageing slopes and 14% greater genome-wide CpG methylation change, biased towards methylation gains. Mean methylation and methylation entropy also followed different developmental trajectories across colonies. Longitudinal microbiome changes were not significantly associated with methylation reorganization. However, adult microbial composition along one Bray-Curtis gradient was associated with epigenetic age acceleration, accounting for initial epigenetic age. Together, these findings suggest that contrasting microbial histories are associated with distinct patterns of microbial development and host epigenetic variation, without necessarily altering average epigenetic-ageing rates. Whether specific microbial functions contribute to these differences remains a key question for future research.

## BACKGROUND

The gastrointestinal tract hosts a diverse and dynamic community of microorganisms, termed the gut microbiome, which plays a central role in host physiology and fitness [1]. Through the production of metabolites and signalling molecules, gut microbes influence host development, nutrient metabolism, and immune function [2]. Consequently, disruptions to the microbiome can have important physiological consequences including inflammation, impaired health, and increased disease susceptibility [3–5]. As such, dysbiosis, or disruption of normal microbial communities, is now considered a ‘hallmark of ageing’ [6], with growing evidence that microbial communities can mediate decline and health across the lifespan [7]. Understanding how microbes develop and change with age may provide key insights into variation in host ageing trajectories.

The gut microbiome undergoes substantial changes across the lifespan, starting early in life when microbial communities are shaped by maternal transmission, environmental exposure, and diet [8, 9]. Microbiome composition generally stabilizes during adulthood before shifting again later in life [10, 11]. Across vertebrates, microbial alpha diversity often increases with age [11, 11–16], although declines have also been reported [17, 18]. However, changes in microbial diversity do not necessarily reflect changes in microbial function, which also depend on the identity and relative abundance of community members. Across vertebrates, ageing is associated with shifts in microbial composition and metabolic functions [1, 4, 19, 20], as well as changes in how similar microbial communities are among individuals [12, 21].

Beyond effects on host metabolism, immunity, and intestinal integrity [22], gut microbes may also influence ageing via DNA methylation (DNAm). DNAm involves the addition of methyl groups to DNA, typically at cytosine–guanine (CpG) sites, and plays an important role in regulating transcription. Microbes may influence these patterns via the production and metabolism of nutrients such as vitamins B9 and B12, which contribute to one-carbon metabolism and the availability of methyl donors used by DNA methyltransferases [23–25]. Microbial exposure can also influence the enzymes that establish and modify methylation patterns. For example, experimental studies in mice have demonstrated microbiota-dependent changes in intestinal DNA methylation during development, including changes at regulatory regions mediated by TET2/3-dependent demethylation [26, 27]. Together, these findings suggest that DNAm may provide a molecular pathway through which gut microbial communities can influence host development and potentially ageing.

As organisms age, their methylomes undergo widespread reorganization: some genomic regions gain methylation, others lose it, and methylation patterns become less consistent across cells [28–31]. These changes reflect programmed developmental regulation, environmental influences, and stochastic errors in epigenetic maintenance. Across mammals, ageing is often associated with methylation gains near transcription start sites, particularly at promoters of developmental genes, alongside losses in gene bodies and intergenic regions. Methylation patterns may also become increasingly variable through epigenetic drift, potentially reflecting a gradual loss of epigenetic fidelity [32]. Such variability can be characterized using methylation entropy, which increases when a genomic site becomes less consistently methylated across DNA copies [33]. Individuals may experience age-related methylation changes at different rates, and variation in this epigenetic ageing can be investigated using clocks that estimate age from predictable DNAm patterns [34, 35]. Individuals whose predicted epigenetic age exceeds that expected for their chronological age exhibit epigenetic age acceleration (EAA), which has been associated with poorer health and increased mortality risk [36, 37].

Emerging evidence suggests that gut microbial communities may influence age-related DNA methylation patterns and epigenetic ageing. In mice, the presence of gut microbiota accelerated age-associated methylation changes in colonic tissue, particularly under inflammatory conditions [38]. In humans, gut microbial diversity and the abundance of specific bacterial taxa have been associated with epigenetic age acceleration (EAA), including associations of *Anaerostipes hadrus* with lower EAA and *Dorea longicatena* with higher EAA [39]. Mendelian randomization studies have also identified microbial taxa potentially associated with EAA, although causal relationships remain uncertain [40–42]. More recently, microbiome composition was found to predict DNAm-based ageing pace but not age acceleration, estimated using several chronological-age clocks [43]. However, whether microbial community composition and development are associated with broader methylome reorganization, beyond differences in epigenetic age estimates, remains largely unexplored.

Here, we investigated longitudinal changes in the gut microbiome and host DNA methylation at weaning and 11 months of age in wood mice (*Apodemus sylvaticus*), an age beyond the typical lifespan of wild individuals but well within the potential lifespan of captive mice (i.e., ∼18-24 months). We compared two colonies with contrasting microbial histories maintained under broadly standardized laboratory conditions: a Wild-like colony that retains substantial (∼70%) microbiome overlap with wild wood mice, and a Lab-like colony whose microbiome more closely resembles that of conventional laboratory mice (*Mus musculus domesticus*) following caesarean rederivation and cross-fostering [44, 45]. This system allowed us to investigate whether differences in microbial community composition and development are associated with host epigenetic variation within the same species and under broadly comparable environmental conditions. We first characterized developmental changes in microbial diversity, composition, and between-individual variability, predicting that Wild-like mice would retain greater microbial diversity and compositional heterogeneity. We then examined methylome reorganization and epigenetic ageing, hypothesizing that differences in microbial composition and development would be associated with the extent of age-related methylation changes and individual variation in epigenetic age acceleration.

## METHODS

### Sample Collection

Two captive wood mouse (*Apodemus sylvaticus*) colonies with contrasting microbial histories were used in this study: Wild-like and Lab-like. The Wild-like colony originated from wild-caught wood mice and has been maintained in captivity for multiple generations. The colony has been maintained at the University of Edinburgh since 2011, with the current breeding population established from additional wild-derived stock in 2016 from Fera Science Ltd. The Lab-like colony was established in 2017 through caesarean rederivation of Wild-like pups and cross-fostering to CD1 laboratory mice (*Mus musculus*), establishing a colony with reduced exposure to the original Wild-like microbiota [44]. Both colonies were maintained under standardised specific-pathogen-free (SPF) laboratory husbandry, including individually ventilated cages, a 12-hour light cycle, controlled temperature, and *ad libitum* access to the same food and water. The colonies were housed in separate animal facilities within the same building, with restricted movement between them to limit microbial cross-contamination.

Mice from both colonies were born within approximately one week in January 2023, comprising four litters from each colony (Lab-like: n = 21; Wild-like: n = 24). Faecal samples and ear biopsies were collected at weaning (25–32 days old), after which mice were housed in single-sex cages. Mice were maintained under standard husbandry conditions without experimental interventions until approximately 11 months of age (317–324 days old), when final faecal samples and ear biopsies were collected. The interval between sampling timepoints was identical across individuals, despite differences of up to one week in chronological age. Ear biopsies were stored at −80°C until DNA extraction and methylation profiling in 2024.

### Microbiome Processing

DNA was extracted from faecal samples using the QIAamp PowerFecal Pro DNA Kit (Qiagen Ltd, UK), following the manufacturer’s instructions. Extractions were performed in batches of 24 samples, including at least one water-only negative control per batch. Samples were homogenised, and ≤0.03 g aliquots were lysed using PowerBead Pro tubes. Following inhibitor removal and purification, DNA was eluted in 50 µl elution buffer, quantified using NanoDrop spectrophotometry, and stored at −20°C.

Library preparation and 16S rRNA gene amplicon sequencing were performed at the Integrated Microbiome Resource (IMR), Dalhousie University, Canada. The V4–V5 region of the 16S rRNA gene was amplified using the 515FB (forward) and 926R (reverse) primers and sequenced using paired-end Illumina sequencing, alongside appropriate controls. Raw sequencing reads were processed using the DADA2 pipeline (v1.22.0) to filter low-quality reads [46], infer amplicon sequence variants (ASVs), merge paired-end reads, and remove chimeric sequences. ASVs were inferred using pooled sample information to improve the detection of low-abundance variants across samples. Water-only and primer-only negative controls, a commercial mock-community control (ATCC MSA-1003), and pooled biological controls were included to assess contamination and technical performance.

Non-bacterial sequences, unassigned taxa, and potential contaminants were removed. Contaminants were identified using the prevalence-based method in the decontam R package [47], comparing ASV occurrence in negative controls and biological samples with a classification threshold of 0.5. Three ASVs were flagged as potential contaminants and removed (**Table S1**). The negative control contained 108 reads, compared with 29,448 and 46,660 reads in the mock-community and biological controls (**Table S2; Fig. S1**).

The final dataset comprised 89 faecal samples from 45 individual wood mice (Lab-like: 21 weaning, 20 adult; Wild-like: 24 weaning, 24 adult), containing 4,294,044 total reads (mean = 48,248 per sample; range = 30,222–68,357) and 3,259 unique ASVs. Of these mice, 44 were sampled at both timepoints (20 Lab-like; 24 Wild-like).

### Methylome Processing

Genomic DNA was extracted from ear biopsies using the Qiagen Blood and Tissue kit and bisulfite-converted using the Zymo EZ-96 DNA Methylation-Gold (D5007) or EZ-96 DNA Methylation Kit (D5004), with at least 300 ng of DNA used per sample. DNA methylation was measured using the custom HorvathMammalMethylChip40 Illumina methylation array (Arneson et al., 2022), which contains >37,000 probes targeting conserved regions of mammalian genomes.

Raw methylation data was processed using the minfi R package [48]. Samples with >20% of probes failing the detection thresholds (p > 0.01) were excluded, and probes failing this threshold in ≥ 10% of samples were removed, i.e., 5639 probes but no samples. Signal intensities were normalized using Noob, and batch effects were corrected using *ComBat* on logit-transformed (M-value) data, accounting for age and sex. Beta values were then calculated for each CpG site, ranging from 0 (unmethylated) to 1 [fully methylated;,[49]. Array probes were mapped to the wood mouse genome [88.62%; n = 33,220 probes; Accession: PRJEB56948;[50] using QUASR [51] and annotated using ChIPseeker [Yu et al.,[52]. Probes with unambiguous genomic annotations (n = 27,727) were retained for analysis.

DNA methylation data were obtained for 86 ear biopsies from 45 mice (Lab-like: 21 weaning, 20 adult; Wild-like: 21 weaning, 24 adult). Four mice lacked DNAm data at one timepoint, yielding 41 complete DNAm pairs (20 Lab-like; 21 Wild-like). All 86 DNAm samples had corresponding microbiome samples. The four unpaired samples were retained wherever the analysis did not require within-individual changes.

### Statistical Analyses

#### Alpha Diversity

Alpha diversity was quantified as observed ASV richness, Shannon diversity, inverse Simpson diversity, and Faith’s phylogenetic diversity (PD). To account for differences in sequencing depth, samples were rarefied without replacement to 30,222 reads (the minimum depth in the dataset) 100 times; diversity estimates were averaged across iterations for each sample [53]. Pearson correlations among sample-level means were used to assess redundancy among metrics. Observed richness, Shannon diversity, and inverse Simpson diversity were strongly correlated, whereas Faith’s PD was weakly correlated with all other metrics; consequently, analyses focused on Shannon diversity (taxonomic richness and evenness) and Faith’s PD (phylogenetic breadth). Gaussian mixed-effects models included population, timepoint, their interaction, and sex as fixed effects, and mouse identity as a random effect. Type III Wald χ² tests were followed by four planned estimated-marginal-means contrasts: population differences at each timepoint and changes over time within each population. Model assumptions were evaluated using DHARMa residual diagnostics, and results were compared with models fitted to unrarefied diversity estimates.

#### Beta Diversity

Beta diversity was quantified using Bray–Curtis dissimilarity calculated from relative abundances and binary Jaccard dissimilarity representing ASV presence/absence. ASVs detected at ≥5 reads in at least 10% of samples were retained (425 ASVs). Cross-sectional population differences were tested separately at weaning and 11 months by PERMANOVA, including population and sex as predictors. These analyses used 89 microbiome samples; longitudinal analyses used the 44 mice with microbiome samples at both stages. To compare changes over time, Bray–Curtis and Jaccard distances were represented in Lingoes-corrected principal coordinates analysis (PCoA) space. Each mouse’s change vector was defined by adult-minus-weaning coordinates across retained positive axes. Population differences in mouse-level change vectors were assessed by PERMANOVA, with sex included as a covariate; dispersion of change vectors was evaluated to distinguish shifts in their distributions from differences in between-mouse variability. The magnitude of each mouse’s direct weaning-to-adult dissimilarity was additionally compared using sex-adjusted linear models. Between-individual dispersion was tested at each age by PERMDISP, while longitudinal changes in distance to population-by-timepoint centroids were assessed with Gaussian mixed-effects models including population, timepoint, their interaction, sex, and mouse random effect. PERMANOVA and PERMDISP used 9,999 permutations. Jaccard analyses were repeated following rarefaction as a sequencing-depth sensitivity analysis.

#### Differential Abundance

Differential abundance was evaluated at the ASV level with MaAsLin3 [54]. Relative abundances were calculated against each complete sample library before ASV filtering, which retained ASVS in ≥ 5 reads in ≥ 10% of samples (425 ASVs retained from 89 samples). Each longitudinal mixed-effects model included population, timepoint, their interaction, sex, and standardized log10 sequencing depth, with mouse identity as a random effect. MaAsLin3 used log-transformed abundance data and median-comparison abundance modelling. Treatment contrasts used Lab-like and weaning as reference levels. Five planned contrasts assessed population differences at weaning and adulthood, developmental change within each population, and the population × timepoint interaction. P-values were adjusted using the Benjamini–Hochberg procedure, with FDR q < 0.05 considered significant.

#### Population differences in DNA methylation organisation

We examined DNAm dynamics using 27,727 retained CpGs. Sample-level methylation and entropy models and epigenetic-age summaries used all 86 samples from 45 mice, whereas within-individual changes used the 41 paired mice (20 Lab-like; 21 Wild-like). Given the relatively small sample size, we focused on broad measures of methylation dynamics rather than individual CpGs or functional pathways. We summarized methylation levels in two ways: (1) mean methylation, calculated across CpGs for each sample to characterize overall methylation levels; and (2) mean absolute CpG change, calculated as the average absolute difference at each CpG between weaning and adulthood, which quantifies the magnitude of methylome reorganization irrespective of direction. Differences in mean methylation levels were tested using a linear mixed-effects model with population, timepoint, their interaction, and sex as fixed effects, and mouse identity as a random effect. Population differences in mean and median absolute CpG change were tested using separate linear models with population and sex as fixed effects.

To summarize age-related changes in the uniformity of methylation states across DNA copies at a given CpG, we calculated binary entropy at each CpG as H(β) = −βlog₂(β) *−* (1*−*β)log₂(1*−*β) and averaged across all 27,727 CpGs per sample. Higher entropy reflects more intermediate methylation levels, potentially indicating greater variability in methylation states across DNA copies. Population differences in entropy were tested using a linear mixed-effects model with population, timepoint, their interaction, and sex as fixed effects, and mouse identity as a random effect.

To assess whether methylation profiles became more heterogeneous among individuals during development, we calculated each mouse’s root-mean-square (RMS) distance from its population- and timepoint-specific methylation centroid, defined as the average methylation profile across CpGs. Greater distances indicate greater between-individual variation, allowing us to test whether populations differed in how consistently their methylomes developed. Differences in heterogeneity change between weaning and adulthood were tested using 4,999 permutations of whole-mouse population assignments within sex groups, recalculating centroids at each permutation. We repeated the analysis excluding one Wild-like mouse with an unusually large adult centroid distance to assess the robustness of the results.

Genomic annotations from the wood mouse reference genome were used to classify retained CpGs into seven primary categories: promoter, 5′ UTR, exon, intron, 3′ UTR, downstream and intergenic. Multiple annotation records for the same probe were collapsed only where the region assignment was unambiguous. For each paired mouse and region, we calculated the mean signed CpG methylation change (adult minus weaning beta value) and mean absolute change. We also summarised, descriptively, the proportion of CpGs in each region showing positive or negative population-mean change; these signs do not denote individually significant differentially methylated sites. Mouse-level regional summaries were analysed in separate linear mixed-effects models for signed and absolute change, with population, region, their interaction, and sex as fixed effects and mouse identity as a random effect. The region-specific residual variances were modelled using an *nlme* variance-identification structure (varIdent). Region-specific residual variances were permitted using a heteroscedastic mixed-model structure after comparison with equal-variance alternatives.

#### Associations between microbiome variation and DNA methylation

To investigate whether microbiome development was associated with host epigenetic changes, we examined two complementary outcomes: genome-wide methylome reorganization and epigenetic age acceleration (EAA). The former captures the overall magnitude of methylation changes across CpGs, whereas the latter measures deviations from expected epigenetic age. Epigenetic age was estimated using a wood mouse-specific epigenetic clock consisting of 177 age-associated CpG sites (Wolf et al., 2026). EAA was calculated as the residual from a linear regression of predicted epigenetic age against chronological age, fitted separately at weaning and adulthood to account for differences in the age distributions of the two sampling periods.

We first tested whether longitudinal changes in microbiome diversity and composition were associated with methylome reorganization in 41 mice with paired samples (20 Lab-like; 21 Wild-like). Each model predicted mean absolute CpG change from a single mean-centred microbiome-change measure: change in Shannon diversity, change in Faith’s PD, Bray–Curtis turnover, or Jaccard turnover, which represent changes in taxonomic diversity, phylogenetic breadth, abundance-weighted community turnover, and ASV-membership turnover, respectively. Each model included the microbiome-change metric, population, their interaction, and sex as fixed effects. Shannon and Bray–Curtis were the primary diversity and composition measures; Faith’s PD and Jaccard provided complementary sensitivity analyses.

To examine associations between microbiome characteristics and adult EAA, we first fitted separate models for Shannon diversity or Faith’s PD measured at weaning or adulthood, including population, the alpha-diversity metric, their interaction, sex and weaning EAA. For microbial composition, we used the age-specific Bray–Curtis and Jaccard PCoA coordinates estimated across the full eligible microbiome cohort (89 samples), retaining coordinates only for the 41 paired mice with DNAm data in the EAA models. Separate models for each age and distance metric included population, PC1, PC2, population × PC1, population × PC2, sex, and weaning EAA. The first two axes were examined individually; no joint tests or combined alpha-diversity-composition models were fitted. Bray–Curtis ordination gradients were described using Spearman correlations of ASV relative abundances with PC1 or PC2.

## RESULTS

### Core Microbiome

Across both colonies, development was characterised by expansion and increasing convergence of the highly prevalent gut microbiome core (**Fig. 1**). With ASV detection defined as at least five reads in one or more samples per group and no minimum prevalence filter, 315 ASVs were shared among all four population × age groups (**Fig. 1B**). The ≥90% core increased from 103 to 168 ASVs in Lab-like mice and from 92 to 166 in Wild-like mice over time (**Fig. 1C; Fig. S2**), with most weaning-core ASVs retained and substantial numbers gained by 11 months (**Fig. 1D**). Accordingly, the shared core increased from 85 ASVs at weaning to 161 at 11 months, representing 77% and 93% of the combined core, respectively, while population-specific core ASVs declined markedly (**Fig. 1E–F**). Together, these results show that despite contrasting microbiome histories, the colonies shared an increasingly large fraction of their core ASVs with age.

**Figure 1.**
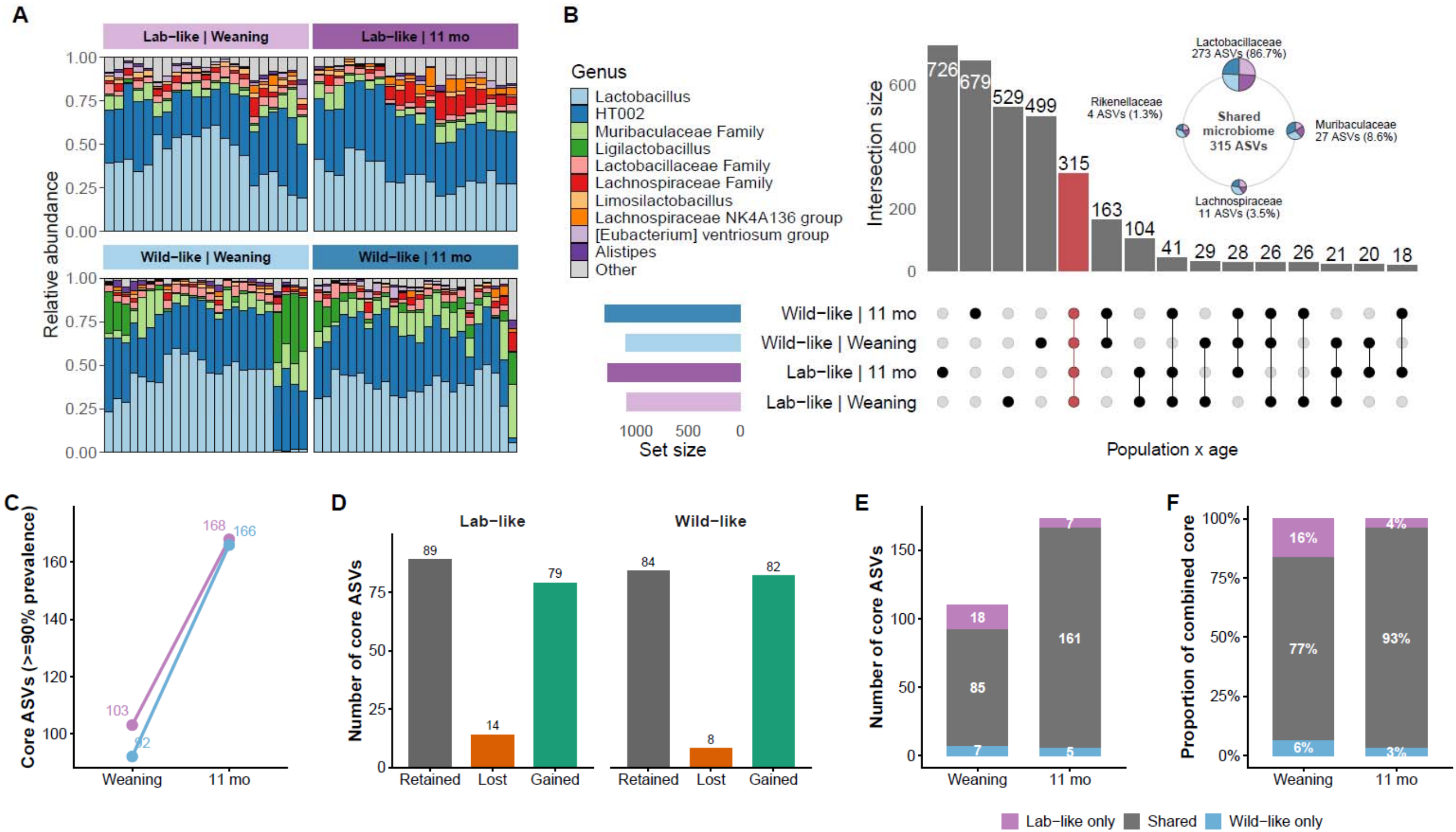
Development and convergence of the gut microbiome core across contrasting microbiome histories. **(A)** Genus-level relative abundance of gut microbial communities in Lab-like and Wild-like mice at weaning and 11 months. **(B)** UpSet plot showing overlap among ASVs detected in at least one sample within each population × age group (≥5 reads per sample, with no minimum prevalence threshold). The inset summarizes the taxonomic composition of ASVs shared across all four groups. Pie area is proportional to the percentage of shared ASVs assigned to each bacterial family, while pie slices represent the distribution of that family’s mean relative abundance across the four groups. **(C)** Number of core ASVs, defined as ASVs detected in ≥90% of samples within each group, at weaning and 11 months. **(D)** Core microbiome turnover between weaning and 11 months, showing ASVs retained, lost, or gained within each population. **(E)** Number of core ASVs shared between populations or unique to Lab-like or Wild-like mice at each age. **(F)** The same overlap expressed as a proportion of the combined core at each age. Core prevalence was calculated independently within each population × age group.

### Alpha Diversity

Observed richness, Shannon diversity, and inverse Simpson diversity were strongly correlated (Pearson’s r = 0.86-0.96, n = 89 samples, all P < 0.001), whereas Faith’s PD was weakly correlated with these metrics (r = 0.057–0.168, P = 0.12–0.60; **Table S3**). We therefore modelled Shannon diversity and Faith’s PD (**Fig. 2A–B**). Shannon diversity exhibited a population × timepoint interaction (χ²_₁_ = 5.45, P = 0.02; **Table S4**). Populations did not differ at weaning (P = 0.79), but Wild-like mice had higher Shannon diversity at 11 months (P < 0.001). Shannon diversity increased within Wild-like mice (P < 0.001), but not Lab-like mice (P = 0.92). Faith’s PD increased with age (χ²_₁_ = 22.67, P < 0.001) in both Lab-like (P = 0.0036) and Wild-like mice (P < 0.001), without a population × timepoint interaction (P = 0.628). Unrarefied sensitivity analyses gave closely similar estimates and confidence intervals (**Fig. S3**).

**Figure 2.**
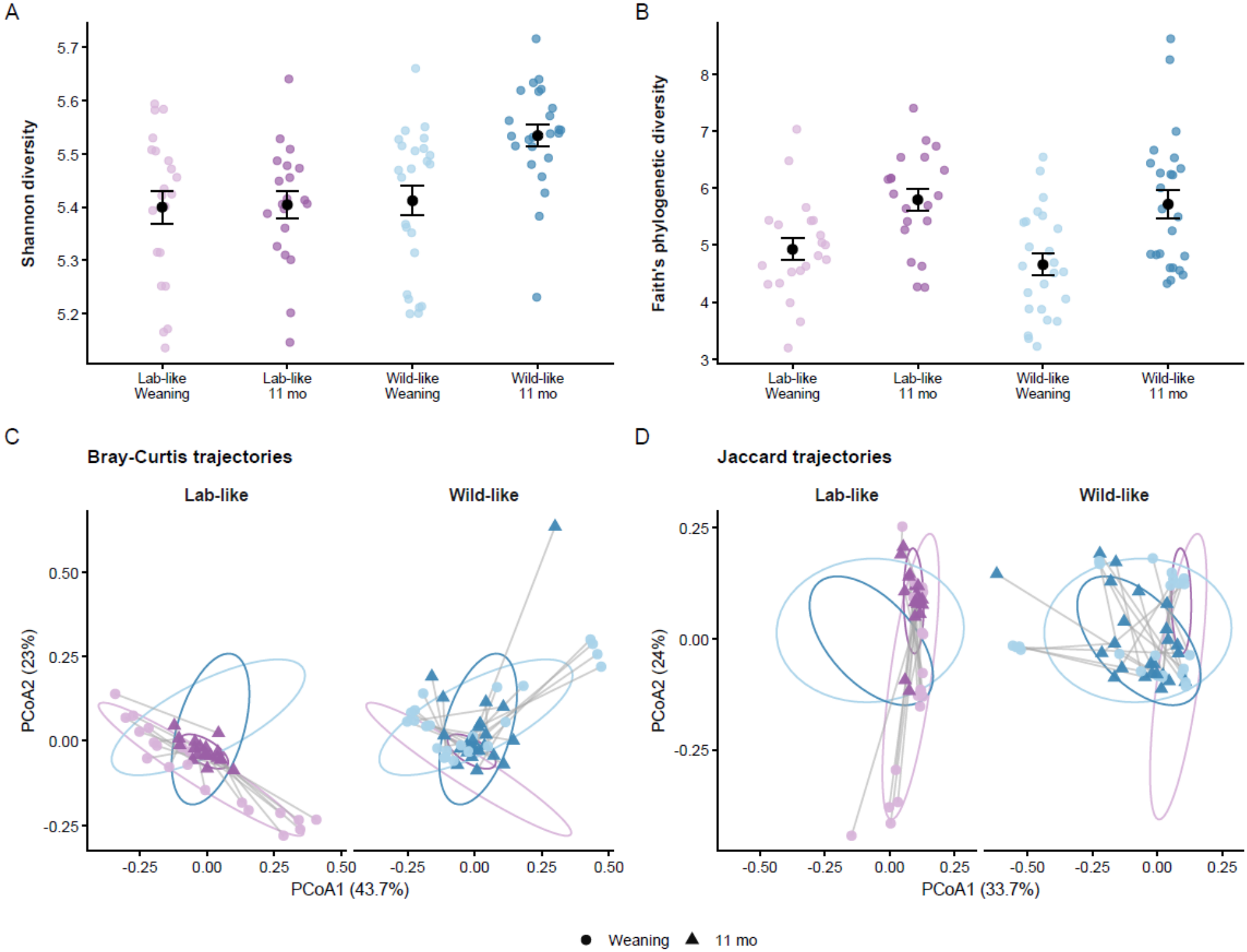
Longitudinal changes in gut microbiome alpha and beta diversity across contrasting microbiome histories. **(A)** Shannon diversity and **(B)** Faith’s phylogenetic diversity in Lab-like and Wild-like mice at weaning and 11 months of age. Individual points represent samples, with black points and error bars indicating group means ± SE. **(C)** Bray–Curtis and **(D)** unweighted UniFrac principal coordinates analyses (PCoA) showing longitudinal changes in gut microbiome composition. Grey lines connect repeated measurements from individual mice. Population-specific trajectories are displayed separately, with 68% normal-distribution ellipses for all four population × timepoint groups shown in each subpanel to illustrate compositional overlap.

### Beta Diversity

Lab-like and Wild-like microbial communities differed at weaning and 11 months for both Bray–Curtis (weaning: R² = 0.096, P = 0.0083; adult: R² = 0.138, P < 0.001) and Jaccard dissimilarity (weaning: R² = 0.130, P < 0.001; adult: R² = 0.225, P < 0.001; **Fig. 2C–D; Table S5**). Longitudinal change-vector PERMANOVAs also differed between colonies for Bray–Curtis (R² = 0.039, P = 0.0214) and Jaccard (R² = 0.050, P = 0.0021), indicating different distributions of individual change over time (**Table S6**). The Jaccard change vectors also differed in dispersion (P = 0.0455), indicating that variation in trajectory dispersion may contribute to this result (**Table S6**). The magnitude of within-mouse turnover was comparable between populations (Bray–Curtis: P = 0.871; Jaccard: P = 0.148; **Table S7**). Population dispersion did not differ at weaning (both P > 0.30). At 11 months, Wild-like mice showed greater dispersion for Jaccard (P = 0.0015), but not Bray–Curtis space (P = 0.306; **Table S8**). Longitudinal distance-to-centroid models did not detect population x timepoint interactions for either metric (Bray–Curtis: P = 0.097; Jaccard: P = 0.211), providing no formal evidence that age-related changes in between-mouse heterogeneity differed between populations (**Table S9**). Rarefied Jaccard analyses supported similar conclusions (**Tables S10-S12**).

### Differential Abundance

Differential-abundance analysis identified 49 unique, significant ASVs across the five planned contrasts (57 significant ASV–contrast associations; Benjamini–Hochberg FDR q < 0.05; **Fig. 3**). Twenty-five ASVs differed between populations at weaning, whereas none differed significantly at 11 months (**Table S13**). Nineteen ASVs changed from weaning to adulthood within Lab-like mice, compared with nine within Wild-like mice. Significant ASVs were predominantly assigned to Lactobacillaceae (46 of 49), with one Muribaculaceae and two Lachnospiraceae ASVs. Four ASVs showed significant population x timepoint interactions (**Fig. 3B**). These results indicate that population differences at individual ASVs were more numerous at weaning, whereas developmental shifts involved partially distinct sets of ASVs in the two populations.

**Figure 3.**
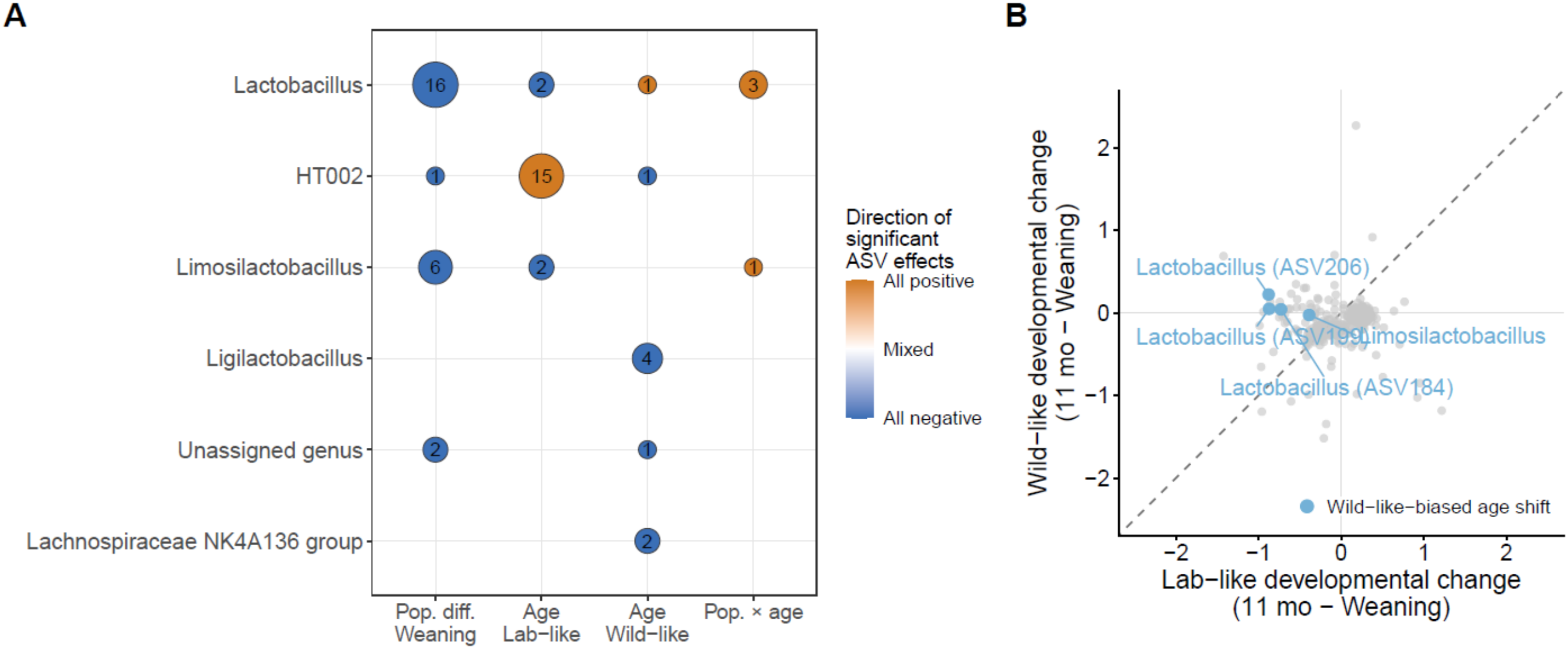
Differential abundance of gut microbial ASVs across populations and development. (A) Significant ASV-level associations summarized by genus across five planned contrasts: population differences at weaning and 11 months, temporal changes within each population, and the population × timepoint interaction. Bubble size and the number within each bubble indicate the number of FDR-significant ASVs assigned to each genus, while colour represents the balance of positive and negative effects among significant ASVs. (B) Developmental abundance-change coefficients (11 mo − Weaning) for each tested ASV in Lab-like (x-axis) and Wild-like (y-axis) mice. Grey points represent ASVs without significant population × timepoint interactions, whereas coloured and labelled points identify the seven ASVs with significant interactions. Blue indicates more positive developmental change in Wild-like mice and purple indicates more positive change in Lab-like mice. The dashed line indicates equal developmental change between populations.

### Population differences in DNA methylation organization

Epigenetic age increased between weaning and adulthood in both populations, with comparable mean epigenetic-ageing rates (Lab-like: 0.974; Wild-like: 0.949; P = 0.372) but greater variation among Wild-like mice (**Fig. 4A**). The standard deviation of individual ageing slopes was significantly different: 0.105 in Wild-like mice versus 0.061 in Lab-like mice (P = 0.0246; **Table S14**).

**Figure 4.**
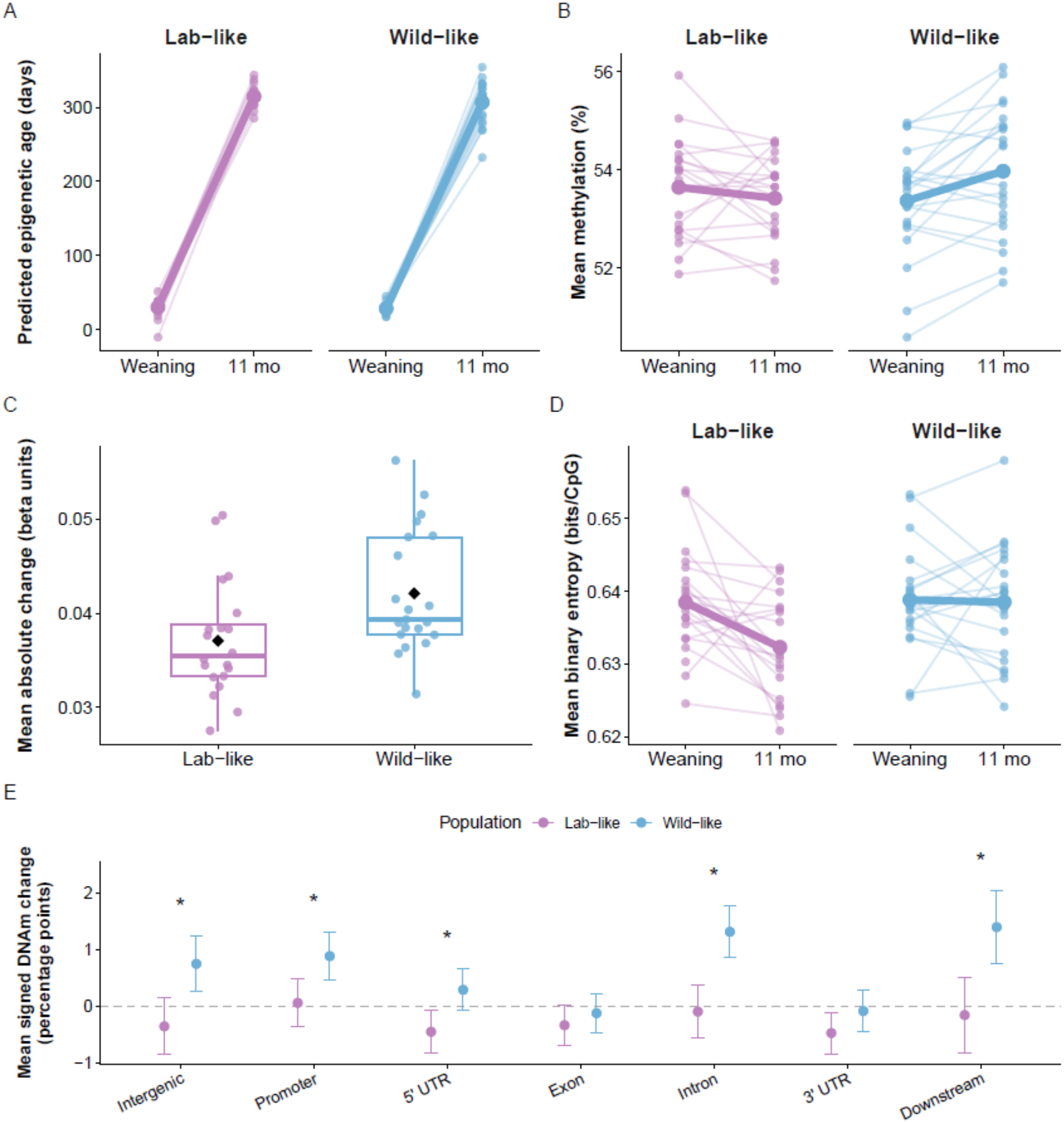
Changes in epigenetic age and DNA methylation between weaning and adulthood. **(A)** Predicted epigenetic age (days) at weaning and 11 months, estimated using a wood mouse-specific epigenetic clock. **(B)** Mean methylation across CpGs at each timepoint. **(C)** Mean absolute CpG methylation change, representing the magnitude of within-individual methylation changes irrespective of direction. Points represent individual mice, boxes indicate the interquartile range and median, and black diamonds indicate population means. **(D)** Mean methylation entropy, with higher values reflecting a greater prevalence of intermediate methylation levels across CpGs. **(E)** Estimated mean signed methylation change from weaning to 11 months across seven genomic regions, calculated separately for Lab-like and Wild-like mice. Points represent model-estimated means with 95% confidence intervals. Positive and negative values indicate net methylation gains and losses, respectively.. In A, B, and D, thin lines connect repeated timepoints of each mouse, and thick lines connect population means.

Mean DNAm followed different developmental trajectories (population × timepoint: β = 0.00207, P = 0.008; **Fig. 4B**): methylation increased in Wild-like mice (53.37% to 53.98%) but decreased slightly in Lab-like mice (53.65% to 53.43%; **Table S15**). The population and timepoint main effects were not significant (P = 0.748 and 0.209, respectively), and males had lower mean methylation than females (P = 0.016). Wild-like mice also exhibited greater genome-wide methylome reorganisation (**Fig. 4C**), with mean absolute CpG change approximately 14% higher than in Lab-like mice (β = −0.00253, P = 0.015). Median absolute CpG change supported this difference (β = −0.00153, P = 0.0012; **Table S16**). Across CpGs, the mean within-mouse fraction showing methylation gains was 58.4% in Wild-like mice versus 52.5% in Lab-like mice.

Mean binary methylation entropy declined in Lab-like mice but remained approximately stable in Wild-like mice (**Fig. 4D**), resulting in a population × timepoint interaction (β = 0.00147, P = 0.031; **Table S17**). The population main effect was not significant (P = 0.065), whereas a timepoint effect was detected (P = 0.015); males had lower entropy than females (P = 0.013). The decline in Lab-like mice is consistent with a shift towards more completely methylated or unmethylated CpGs.

Between-individual methylome dispersion declined slightly in Lab-like mice and increased in Wild-like mice, with a significant population difference in developmental change (P = 0.0414; **Fig. S4**). After excluding the Wild-like mouse with the largest adult centroid distance and recalculating centroids, the difference was attenuated and only marginally significant (P = 0.079).

Genomic annotation revealed that directional methylation changes differed by region and population (**Fig. 4E**). 74.1% of promoter-associated CpGs had a positive population-mean change in Wild-like mice compared with 40.8% in Lab-like mice. In the region-specific mixed model, the population × region interaction was significant for mean signed methylation change (F_₆_,_₂₃₄_ = 13.84, P < 0.001; **Table S18**). Wild-like mice showed greater net methylation gains than Lab-like mice at promoters (difference = 0.827%, 95% CI = 0.237–1.417, P = 0.007), 5′ UTRs (0.741%, P = 0.007), introns (1.410%, P < 0.001) and intergenic CpGs (1.104%, P = 0.003); the downstream category also differed (1.553, P = 0.002), although it contained only 22 CpGs. Differences were not significant for exons or 3′ UTRs. A population × region interaction was also detected for mean absolute methylation change (F_₆_,_₂₃₄_ = 2.49, P = 0.023; **Table S19**), with greater absolute changes in Wild-like mice in 5′ UTRs, exons, introns and intergenic regions (P < 0.05).

### Associations between microbiome variation and DNA methylation

Longitudinal microbiome changes were not significantly associated with mean absolute CpG methylation reorganisation, and no microbiome × population interaction was significant (**Fig. 5A–B; Table S20**). Shannon diversity change was not associated with methylome reorganisation (β = −0.00755, 95% CI = −0.01991 to 0.00481, P = 0.224; interaction P = 0.340). No significant associations were identified for Bray–Curtis turnover (microbiome term P = 0.823; interaction P = 0.948), Faith’s PD change (P = 0.731; interaction P = 0.080) or Jaccard turnover (P = 0.498; interaction P = 0.529). Population differences in the magnitude of methylome change remained evident after accounting for these metrics (all population P < 0.05).

**Figure 5.**
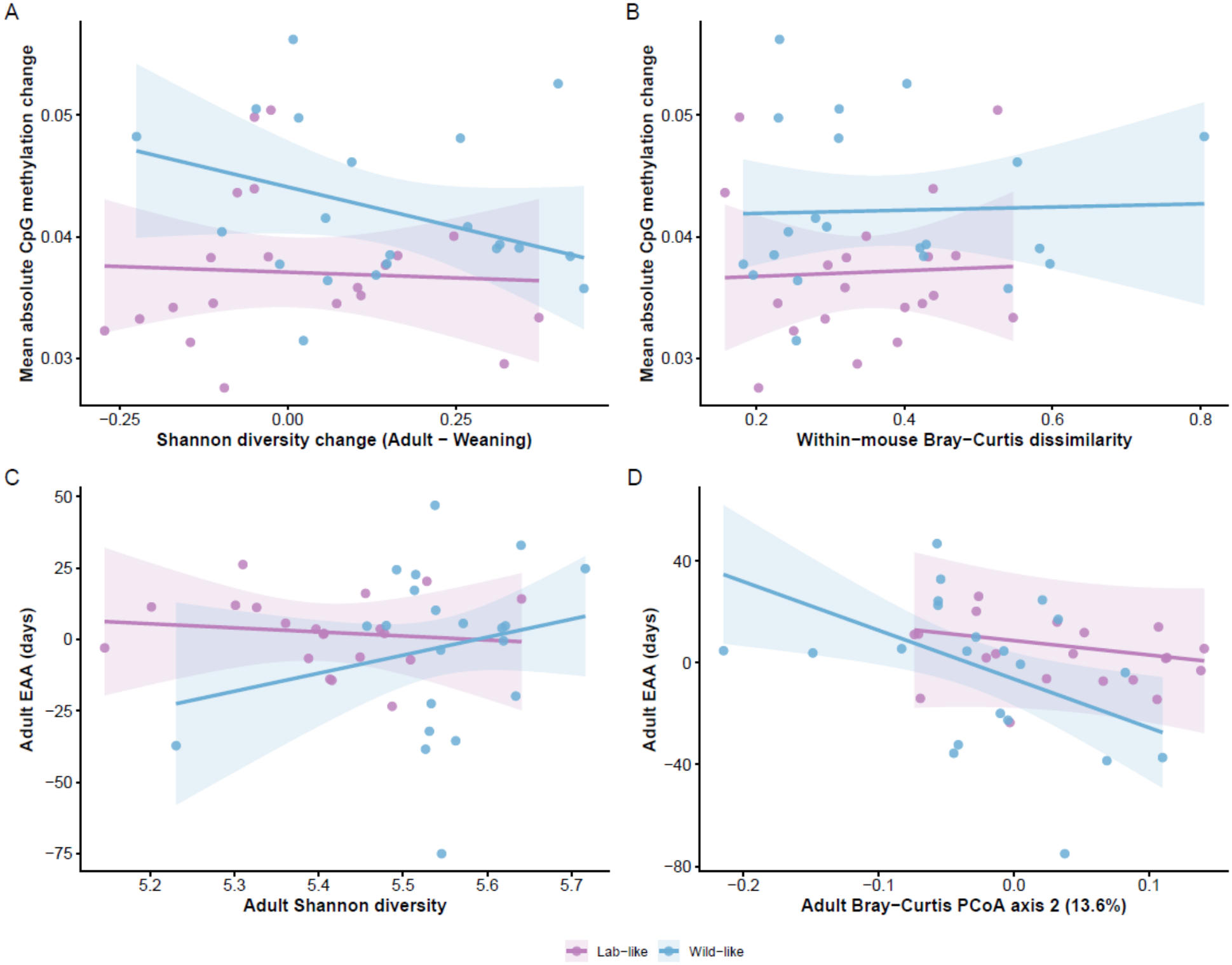
Associations between gut microbiome variation, DNA methylation reorganization, and epigenetic age acceleration in wood mice. **(A)** Change in Shannon diversity (adult − weaning) and **(B)** within-mouse Bray–Curtis dissimilarity in relation to mean absolute CpG methylation change between weaning and adulthood. **(C)** Adult Shannon diversity and **(D)** adult Bray–Curtis principal coordinates analysis (PCoA) axis 2 in relation to adult epigenetic age acceleration (EAA). Adult Bray–Curtis PC2 explained 13.6% of variation in microbial community composition. Each point represents an individual mouse (Lab-like: n = 20; Wild-like: n = 21). Lines indicate population-specific model predictions, with shaded areas representing 95% confidence intervals.

Neither Shannon diversity nor Faith’s PD at weaning or adulthood was significantly associated with adult epigenetic age acceleration (EAA), and their population interactions were nonsignificant (**Fig. 5C; Table S21**). In contrast, adult Bray–Curtis PCoA axis 2 (13.6% of adult compositional variation in the reference ordination) was associated with adult EAA after accounting for sex, weaning EAA, PC1 and both population-by-axis interactions (β = −124.07 days per PC2 unit, 95% CI = −221.98 to −26.16, P = 0.0146; **Fig. 5D**). The population x PC2 interaction was nonsignificant (P = 0.167), and other tested Bray–Curtis and Jaccard axes were not significantly associated with adult EAA.

## DISCUSSION

The microbes an animal inherits may shape more than its gut community; they may also influence how it develops and ages. Here, we investigated this question using two wood mouse (*Apodemus sylvaticus*) colonies with contrasting microbial histories but shared ancestry and comparable laboratory husbandry. The colonies retained striking differences in microbial community composition and host epigenetic dynamics. Wild-like mice developed more diverse and individually variable gut microbiomes, alongside approximately 14% greater DNA methylation change and nearly twice the variability in epigenetic-ageing slopes, despite similar average rates. Remarkably, these differences persisted even as the colonies developed increasingly overlapping core microbiomes. Although we found limited evidence directly linking individual microbiome changes to methylome remodelling, adult microbial composition was associated with epigenetic age acceleration (EAA) along one community gradient. Together, these findings demonstrate that populations with closely shared host backgrounds can exhibit distinct microbial and epigenetic trajectories, raising the possibility that the legacy of microbial exposure extends beyond community composition to host molecular development.

These colonies offer a striking example of how distinct microbial communities can persist across generations despite shared host ancestry. Previous work has shown that Wild-like mice retain microbiomes resembling those of wild wood mice, whereas Lab-like mice harbour communities more similar to those of their CD1 laboratory foster mothers [44]. Notably, cross-fostering occurred only during colony establishment; subsequent generations were reared by wood mouse parents. This persistence is consistent with lasting effects of maternal microbial transmission [55–58] and the multigenerational maintenance of wild-derived microbiota in laboratory animals [59–61]. Despite their contrasting histories, shared core membership increased from 85 ASVs at weaning to 161 in adulthood, potentially reflecting host-specific microbial filtering under similar husbandry [62–66]. Yet overall community compositions remained distinct, showing that increasing core overlap can coexist with persistent differences in community structure.

Despite increasingly overlapping core microbiomes, the populations changed in distinct ways. Wild-like mice gained both taxonomic diversity and phylogenetic breadth, consistent with microbial diversification around weaning as diet, host immunity, and microbial interactions change [67–69]. Although both populations experienced comparable microbial turnover, their communities changed along different trajectories, with compositional differences persisting into adulthood and becoming more pronounced. Notably, the 161 shared adult core ASVs represented only ∼5% of the 3,259 ASVs detected across the study, leaving considerable diversity beyond this common foundation. Wild-like adults also exhibited greater between-individual variation in bacterial membership. Differential-abundance analyses identified 49 significant ASVs, with all significant population differences occurring at weaning. Many involved Lactobacillaceae, whose products, including lactate and immunomodulatory indole derivatives, can influence intestinal conditions and host immune signalling [70]. Thus, an increasingly shared microbial core can coexist with distinct developmental trajectories and substantial ecological variation, potentially influencing host physiology.

These contrasting microbial profiles were accompanied by differences in host DNA methylation dynamics. Wild-like mice exhibited ∼14% greater methylation change across assayed CpGs, suggesting more extensive epigenetic remodeling, alongside a slight increase in mean methylation, whereas Lab-like mice showed a slight decrease. Methylation entropy, a measure of how frequently CpGs exhibit intermediate methylation levels that has been linked to age-related epigenetic drift, declined in Lab-like mice but remained stable in Wild-like mice [71]. Wild-like mice also exhibited nearly twice the variability in epigenetic-ageing slopes, despite similar average rates, suggesting greater individuality in age-associated methylation patterns. However, greater methylome remodeling does not necessarily indicate accelerated senescence. Although most wild wood mice survive much less than a year, individuals can rarely live up to ∼20 months, suggesting that our sampling period captures development and early adulthood rather than exclusively senescence. Indeed, epigenetic clocks are biased toward developmental processes [72–74]. Thus, greater remodeling and variability in Wild-like mice may reflect differences in developmental regulation or epigenetic plasticity rather than accelerated ageing.

The genomic distribution of methylation changes provides further insight into these contrasting epigenetic trajectories. Wild-like mice exhibited greater net methylation gains in promoters and 5′UTRs, regions associated with transcriptional regulation, where increasing methylation can contribute to gene repression [Jones, 75]. Promoter hypermethylation is a well-established feature of ageing, particularly at developmentally regulated and Polycomb-associated loci [31, Jones et al., 76, 77]. However, Wild-like mice also gained more methylation in intronic and intergenic regions, whereas later-life ageing is often characterized by broader methylation losses outside CpG-rich regulatory regions [76]. Greater absolute methylation change in exons and 3′UTRs further suggests more extensive remodeling within transcribed regions, where methylation may influence transcriptional activity and processing [78]. These mixed patterns resemble neither uniform epigenetic deterioration nor a simple acceleration of typical late-life ageing. Rather, they suggest differences in the regulation of methylation across genomic contexts, potentially reflecting developmental processes alongside ageing-related changes [31, 79].

Despite population differences in microbial and epigenetic dynamics, individual changes in microbiome diversity and composition did not predict the extent of methylome remodeling. However, adult microbial composition was associated with epigenetic age acceleration (EAA): Bray–Curtis PC2, explaining 13.6% of community variation, predicted adult EAA after accounting for weaning EAA (P = 0.015). This gradient primarily distinguished *HT002*- and *Lactobacillus*-associated ASVs within the family Lactobacillaceae, suggesting that variation in closely related bacterial groups may be more relevant to epigenetic ageing than overall microbial diversity. Similar microbiome–epigenetic ageing associations have been reported in humans [39, 43], potentially involving microbial metabolites that influence host epigenetic regulation [80]. This association suggests that particular features of adult microbial community composition may be linked to host epigenetic ageing, even when broader measures of microbiome development are not.

## Conclusions

Together, our findings demonstrate that closely related wood mouse populations can retain distinct microbial and epigenetic trajectories despite generations of broadly comparable husbandry. The greater microbial individuality and methylome remodeling observed in Wild-like mice suggest that contrasting colony histories may be associated with differences in host molecular development, without necessarily accelerating senescence. Although limited sample size, unreplicated colony histories and weak individual-level associations constrain causal interpretation, this system provides an opportunity to investigate the consequences of microbial history experimentally. Reciprocal microbiome transplantation, combined with longitudinal dietary or immune challenges and sampling into later adulthood, could disentangle microbial effects from other colony-specific influences and test whether microbiome history shapes ageing through both molecular trajectories and physiological resilience.

## DECLARATIONS

### Ethics approval and consent to participate

All procedures were conducted under UK Home Office Project Licence 70/8543 in accordance with the Animals (Scientific Procedures) Act 1986 and ScotPIL guidelines.

### Consent for publication

Not applicable.

### Availability of data and materials

The data and code used to reproduce the analyses and figures in this study are available on GitHub at https://github.com/wolfs4e/Methylbiome. Raw sequencing data are available through the European Nucleotide Archive (Accession PRJEB130234).

### Author Contributions

SEW, RB, TJL, ABP and ARS conceptualized the study and developed the methodology. SEW, RB and JR conducted the investigation. SEW and ARS curated the data, and SEW performed the formal analyses, prepared the visualizations and drafted the manuscript. TJL and ABP acquired funding. TJL, ABP and ARS contributed to project administration and supervision. All authors contributed to reviewing and editing the manuscript and read and approved the final version.

## Acknowledgements

We thank the Biological and Veterinary Sciences (BVS) team at the University of Edinburgh, especially Gidona Goodman, Craig Watt, Laraine Wells, Richard Trojca, Jenni Russell, David McIver, and David MacDonald, for their invaluable support with maintenance of the wood mouse colonies.

