## Supplementary material for "Contrasting microbiome histories reveal distinct microbiome and host epigenetic development in the wood mouse": Table S

**Corresponding author:** Sarah E Wolf ([swolf2@ed.ac.uk](mailto:swolf2@ed.ac.uk))

| **Section** | **Fig/Table #** | **Short title** | **Page** |
| --- | --- | --- | --- |
| QC | Table S1 | Potential contaminant ASVs | 2 |
| QC | Table S2 | Sequencing depth summary | 2 |
| QC | Figure S1 | Sequencing depth and quality-control samples | 3 |
| Core microbiome | Figure S2 | Core microbiome prevalence-threshold sensitivity | 4 |
| Alpha diversity | Table S3 | Correlations among alpha-diversity metrics | 4 |
| Alpha diversity | Table S4 | Alpha-diversity models and pairwise contrasts | 5 |
| Alpha diversity | Figure S3 | Alpha-diversity rarefaction sensitivity | 6 |
| Beta diversity | Table S5 | Community composition: cross-sectional PERMANOVA | 6 |
| Beta diversity | Table S6 | Longitudinal community trajectories: PERMANOVA | 6 |
| Beta diversity | Table S7 | Within-individual microbiome turnover | 7 |
| Beta diversity | Table S8 | Community dispersion at each timepoint | 7 |
| Beta diversity | Table S9 | Longitudinal community dispersion | 7 |
| Beta diversity | Table S10 | Rarefaction sensitivity: population composition | 8 |
| Beta diversity | Table S11 | Rarefaction sensitivity: community trajectories | 8 |
| Beta diversity | Table S12 | Rarefaction sensitivity: microbiome turnover | 8 |
| Differential abundance | Table S13 | Significant differential-abundance ASVs | 8 |
| Epigenetic ageing | Table S14 | Epigenetic-ageing slopes and variability | 10 |
| DNA methylation | Table S15 | Longitudinal mean genome-wide methylation | 10 |
| DNA methylation | Table S16 | Mean and median absolute methylation change | 11 |
| DNA methylation | Table S17 | Longitudinal methylation entropy | 11 |
| DNA methylation | Figure S4 | Longitudinal methylome heterogeneity | 12 |
| Genomic regions | Table S18 | Directional methylation changes by genomic region | 13 |
| Genomic regions | Table S19 | Absolute methylation changes by genomic region | 14 |
| Microbiome–DNAm | Table S20 | Microbiome change and methylome reorganization | 14 |
| Microbiome–DNAm | Table S21 | Microbiome characteristics and adult EAA | 15 |

| **Table S1. Amplicon sequence variants (ASVs) identified as potential contaminants during microbiome quality control.** Results from prevalence-based contaminant screening using the *decontam* R package. ASVs were classified as potential contaminants using a threshold of P < 0.5 and removed from downstream analyses. | | | | |
| --- | --- | --- | --- | --- |
| **ASV Sequence** | **P value** | **Prevalence in Biological Samples** | **Reads in Control, Biological Samples** | **Taxa (Order, Family, Genus)** |
| GTGCCAGCCGCCGCGGTAATACGTAGGTCCCGAGCGTTGTCCGGATTTATTGGGCGTAAAGCGAGCGCAGGTGGTTCCTTAAGTCTGATGTAAAAGGCAGTGGCTCAACCATTGTGTGCATTGGAAACTGGGGAACTTGAGTGCAGGAGAGGGGAGTGGAATTCCATGTGTAGCGGTGAAATGCGTAGATATATGGAGGAACACCGGAGGCGAAAGCGGCTCTCTGGCCTGTAACTGACACTGAGGCTCGAAAGCGTGGGGAGCAAACAGGATTAGAAACCCCCGTAGTCCCTGTCTCTT | 0.011 | 0.011 | 31, 41 | Lactobacillales, Streptococcaceae, Lactococcus |
| GTGCCAGCAGCCGCGGTAATACGTAGGTCCCGAGCGTTGTCCGGATTTATTGGGCGTAAAGCGAGCGCAGGCGGTTTCATAAGTCTGAAGTTAAAGGCAGTGGCTTAACCATTGTACGCTTTGGAAACTGTGAGACTTGAGTGCAGAAGGGGAGAGTGGAATTCCATGTGTAGCGGTGAAATGCGTAGATATATGGAGGAACACCGGTGGCGAAAGCGGCTCTCTGGTCTGTAACTGACGCTGAGGCTCGAAAGCGTGGGGAGCAAACAGGATTAGAAACCCCTGTAGTCCCTGTCTCTT | 0.011 | 0.011 | 12, 37 | Lactobacillales, Streptococcaceae, Streptococcus |
| GTGTCAGCCGCCGCGGTAATACGTAGGTGGCAAGCGTTGTCCGGATTTATTGGGCGTAAAGCGAGTGCAGGCGGTTCAATAAGTCTGATGTGAAAGCCTTCGGCTCAACCGGAGAATTGCATCAGAAACTGTTGAACTTGAGTGCAGAAGAGGAGAGTGGAACTCCATGTGTAGCGGTGGAATGCGTAGATATATGGAAGAACACCAGTGGCGAAGGCGGCTCTCTGGTCTGCAACTGACGCTGAGGCTCGAAAGCATGGGTAGCGAACAGGATTAGATACCCCCGTAGTCCCTGTCTCT | 0.467 | 0.933 | 65, 28945 | Lactobacillales, Lactobacillaceae, Lactobacillus |

| **Table S2. Sequencing depth of biological samples and sequencing controls before contaminant filtering.** | | | | |
| --- | --- | --- | --- | --- |
| **ControlType** | **N_samples** | **Median_reads** | **Min_reads** | **Max_reads** |
| Biological sample | 89 | 48173 | 30456 | 69162 |
| Negative control | 1 | 108 | 108 | 108 |
| Mock community | 1 | 29448 | 29448 | 29448 |
| Golden mouse | 1 | 46660 | 46660 | 46660 |

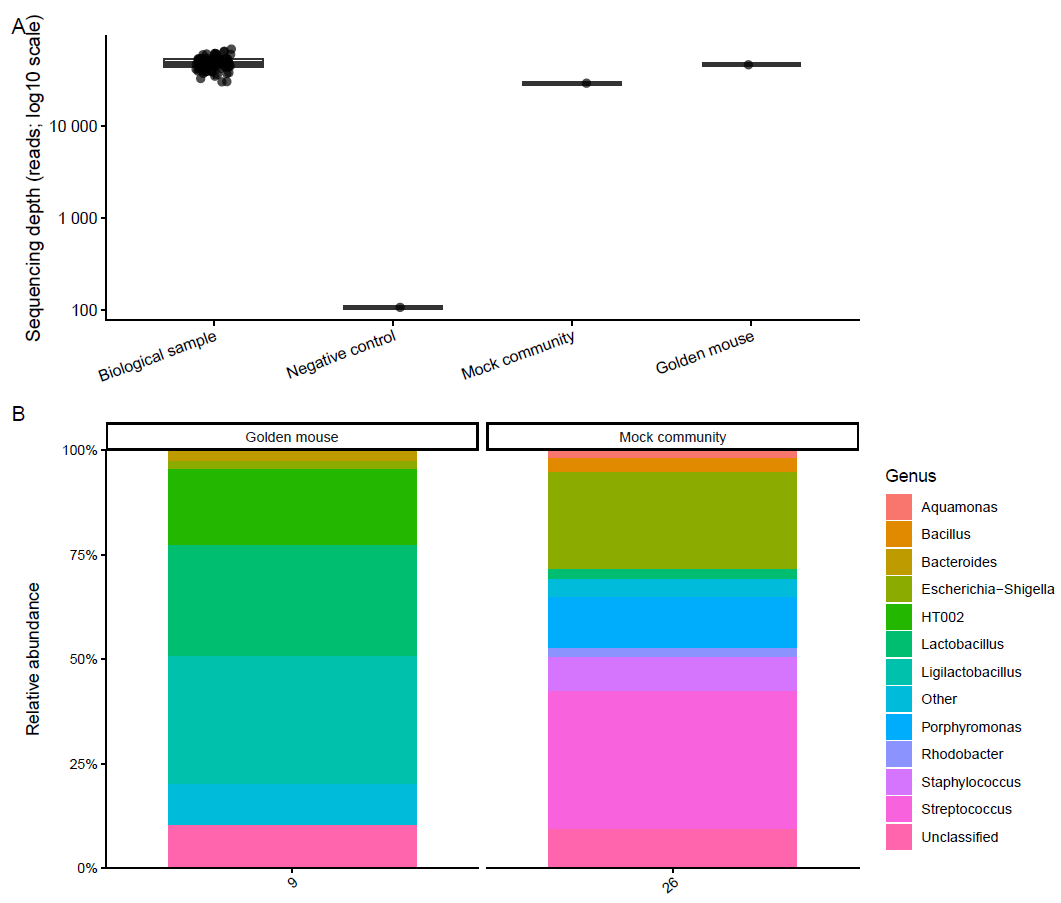

**Figure S1. Sequencing depth and taxonomic composition of microbiome quality-control samples. (A)** Sequencing depth of biological wood mouse samples (n = 89), a negative control, a mock-community control, and a golden mouse biological control. Points represent individual samples, with horizontal bars indicating median sequencing depth. **(B)** Genus-level relative abundance of bacterial genera detected in the golden mouse and mock-community controls.

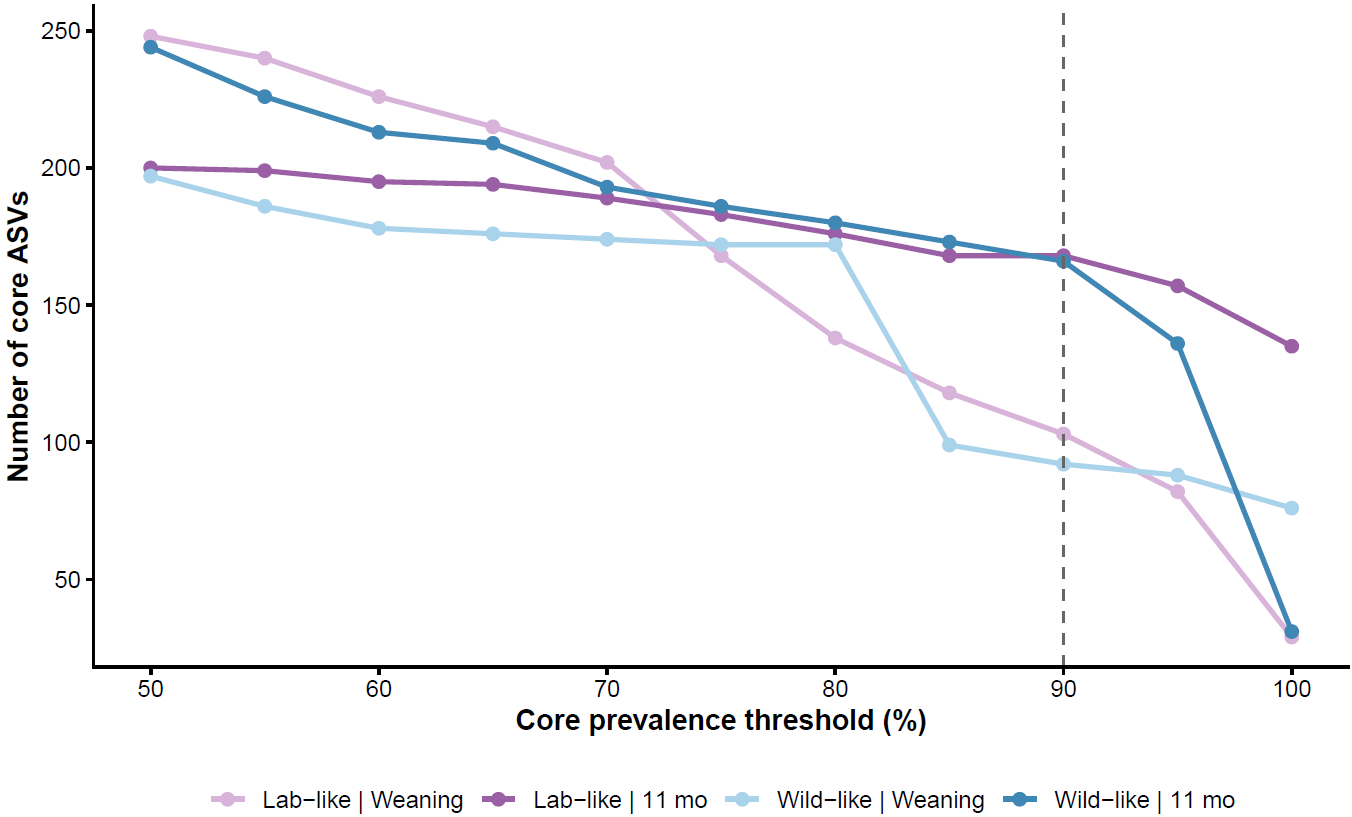

**Figure S2. Sensitivity of core microbiome size to ASV prevalence thresholds.** Number of core amplicon sequence variants (ASVs) identified in Lab-like and Wild-like mice at weaning and 11 months across prevalence thresholds ranging from 50% to 100%. Core ASVs were defined as those detected in at least the specified percentage of samples within each population and timepoint. The dashed vertical line indicates the 90% prevalence threshold used to define the core microbiome in the main analyses.

| **Table S3. Pairwise correlations among alpha-diversity metrics.** | | | | | | |
| --- | --- | --- | --- | --- | --- | --- |
| **Alpha Metric 1** | **Alpha Metric 2** | **N** | **Pearson r** | **CI low** | **CI high** | **p-value** |
| Observed richness | Faith's PD | 89 | 0.168 | -0.042 | 0.364 | 0.116 |
| Observed richness | Shannon diversity | 89 | 0.946 | 0.919 | 0.964 | <0.001 |
| Observed richness | Inverse Simpson | 89 | 0.855 | 0.786 | 0.902 | <0.001 |
| Faith's PD | Shannon diversity | 89 | 0.133 | -0.078 | 0.332 | 0.215 |
| Faith's PD | Inverse Simpson | 89 | 0.057 | -0.153 | 0.262 | 0.595 |
| Shannon diversity | Inverse Simpson | 89 | 0.964 | 0.945 | 0.976 | <0.001 |

| **Table S4. Effects of population, timepoint, and sex on gut microbial alpha diversity. (A)** Type III Wald χ² tests from linear mixed-effects models. **(B)** Estimated marginal mean contrasts comparing populations at each timepoint and changes from weaning to adulthood within each population. | | | | | | |
| --- | --- | --- | --- | --- | --- | --- |
| **A. Overall model effects (Type III Wald Χ^2^ tests)** | | | |  |  |  |
| **Alpha Metric** | **Predictor** | **Χ^2^** | **P value** |  |  |  |
| Shannon | Population | 7.359 | 0.007 |  |  |  |
|  | Timepoint | 6.194 | 0.013 |  |  |  |
|  | Sex | 1.745 | 0.187 |  |  |  |
|  | Population x Timepoint | 5.452 | 0.020 |  |  |  |
| Faith’s Phylogenetic | Population | 0.865 | 0.352 |  |  |  |
|  | Timepoint | 22.668 | 0.000 |  |  |  |
|  | Sex | 1.424 | 0.233 |  |  |  |
|  | Population x Timepoint | 0.235 | 0.628 |  |  |  |
| **B. Pairwise comparisons** | | | | | | |
| **Alpha Metric** | **Contrast** | **Estimate** | **SE** | **z** | **95% CI** | **P value** |
| Shannon | Lab-like − Wild-like at Weaning | -0.010 | 0.036 | -0.272 | [-0.080, 0.060] | 0.786 |
|  | Lab-like − Wild-like at 11 months old | -0.128 | 0.036 | -3.547 | [-0.199, -0.057] | **<0.001** |
|  | Weaning − 11 mo in the Lab-like colony | -0.004 | 0.037 | -0.105 | [-0.077, 0.069] | 0.917 |
|  | Weaning − 11 mo in the Wild-like colony | -0.122 | 0.034 | -3.554 | [-0.190, -0.055] | **<0.001** |
| Faith’s Phylogenetic | Lab-like − Wild-like at Weaning | 0.287 | 0.285 | 1.007 | [-0.272, 0.845] | 0.314 |
|  | Lab-like − Wild-like at 11 months old | 0.091 | 0.289 | 0.314 | [-0.475, 0.656] | 0.753 |
|  | Weaning − 11 mo in the Lab-like colony | -0.867 | 0.298 | -2.911 | [-1.450, -0.283] | **0.004** |
|  | Weaning − 11 mo in the Wild-like colony | -1.063 | 0.275 | -3.865 | [-1.602, -0.524] | **<0.001** |

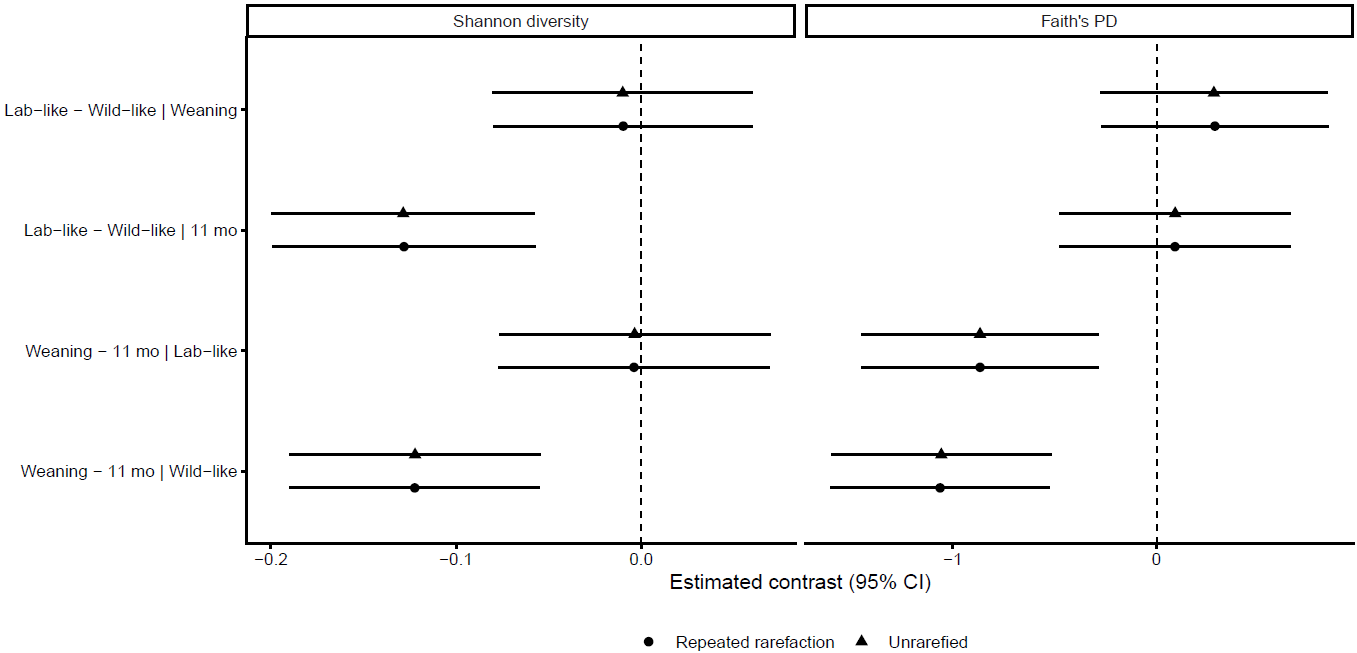

**Figure S3. Sensitivity of gut microbial alpha-diversity results to rarefaction.** Pairwise differences among cohorts estimated using alpha-diversity values averaged across 100 rarefactions to 30,222 reads per sample (circles) and from unrarefied counts (triangles). Points show estimated marginal mean differences with 95% confidence intervals.

| **Table S5. Population differences in gut microbial community composition at weaning and 11 months, as quantified using PERMANOVA analyses.** | | | | | | |
| --- | --- | --- | --- | --- | --- | --- |
| **Beta Metric** | **Timepoint** | **Predictor** | **Sum of Squares** | **R^2^** | **F** | **P value** |
| Bray-Curtis | Weaning | Population | 0.400 | 0.096 | 4.677 | **0.008** |
|  |  | Sex | 0.195 | 0.047 | 2.285 | 0.083 |
|  | 11 months | Population | 0.272 | 0.138 | 6.897 | **<0.001** |
|  |  | Sex | 0.082 | 0.042 | 2.095 | **0.018** |
| Jaccard | Weaning | Population | 0.557 | 0.130 | 6.518 | **<0.001** |
|  |  | Sex | 0.126 | 0.029 | 1.469 | 0.207 |
|  | 11 months | Population | 0.625 | 0.225 | 12.326 | **<0.001** |
|  |  | Sex | 0.078 | 0.028 | 1.533 | 0.146 |

| **Table S6. Population differences in directional changes in gut microbial community composition.** PERMANOVA results compare multivariate microbiome change vectors from weaning to 11 months for Bray–Curtis and Jaccard estimates. Change vectors were calculated as adult-minus-weaning coordinates across PCoA axes (n = 87) for each mouse (n = 44). | | | | | |
| --- | --- | --- | --- | --- | --- |
| **Beta Metric** | **Predictor** | **Sum of Squares** | **R^2^** | **F** | **P value** |
| Bray-Curtis | Population | 0.682 | 0.039 | 1.726 | **0.021** |
|  | Sex | 0.804 | 0.046 | 2.037 | **0.004** |
| Jaccard | Population | 0.966 | 0.050 | 2.230 | **0.002** |
|  | Sex | 0.619 | 0.032 | 1.430 | 0.062 |

| **Table S7. Population differences in the magnitude of within-individual gut microbiome change from weaning to adulthood.** | | | |
| --- | --- | --- | --- |
| **Beta Metric** | **Term** | **F** | **P value** |
| Bray-Curtis | Population | 0.027 | 0.871 |
|  | Sex | 1.617 | 0.211 |
| Jaccard | Population | 2.171 | 0.148 |
|  | Sex | 0.017 | 0.898 |

| **Table S8. Differences in gut microbial community dispersion between Lab-like and Wild-like mice at weaning and 11 months.** Permutational analysis of multivariate dispersion comparing between-individual variation in community composition separately at each timepoint. Dispersion was quantified as distance to the population-specific centroid in principal coordinates analysis space. | | | | | |
| --- | --- | --- | --- | --- | --- |
| **Metric** | **Timepoint** | **Contrast** | **Statistic** | **F** | **P value** |
| Bray-Curtis | Weaning | Population | 1.076 | 1.076 | 0.310 |
|  | 11 months | Population | 1.274 | 1.274 | 0.306 |
| Jaccard | Weaning | Population | 0.387 | 0.387 | 0.531 |
|  | 11 months | Population | 7.041 | 7.041 | **0.002** |

| **Table S9. Effects of population, timepoint, and sex on longitudinal changes in between-individual gut microbiome heterogeneity.** Linear mixed-effects models examine whether microbial community dispersion changed differently in Lab-like vs Wild-like mice from weaning to 11 months old. Dispersion was measured as the distance to population- and timepoint-specific centroids in Bray–Curtis and Jaccard PCoA space (44 paired mice; 88 samples). | | | |
| --- | --- | --- | --- |
| **Metric** | **Predictor** | **Statistic** | **P value** |
| Bray-Curtis | Population | 0.009 | 0.926 |
|  | Timepoint | 20.670 | **<0.001** |
|  | Sex | 0.126 | 0.722 |
|  | Population x Timepoint | 2.749 | 0.097 |
| Jaccard | Population | 7.283 | **0.007** |
|  | Timepoint | 11.368 | **0.001** |
|  | Sex | 0.003 | 0.954 |
|  | Population x Timepoint | 1.562 | 0.211 |

| **Table S10. Sensitivity of population differences in gut microbial community composition to rarefaction.** PERMANOVA results testing population and sex effects on Jaccard dissimilarities calculated from rarefied sequence counts, separately at weaning and 11 months. These analyses assess the robustness of the primary presence–absence community composition results to differences in sequencing depth. | | | | | | |
| --- | --- | --- | --- | --- | --- | --- |
| **Metric** | **Timepoint** | **Predictor** | **Sum of Squares** | **R^2^** | **F** | **P value** |
| Jaccard | Weaning | Population | 0.557 | 0.130 | 6.518 | **<0.001** |
|  | Weaning | Sex | 0.126 | 0.029 | 1.469 | 0.204 |
|  | 11 months | Population | 0.625 | 0.225 | 12.326 | **<0.001** |
|  | 11 months | Sex | 0.078 | 0.028 | 1.533 | 0.151 |

| **Table S11. Sensitivity of longitudinal gut microbial community trajectories to rarefaction.** PERMANOVA results comparing multivariate developmental change vectors between Lab-like and Wild-like mice using Jaccard dissimilarities calculated from rarefied sequence counts. Change vectors represent adult-minus-weaning differences across retained principal coordinates analysis axes for 44 paired mice. | | | | | |
| --- | --- | --- | --- | --- | --- |
| **Metric** | **Predictor** | **Sum of Squares** | **R^2^** | **F** | **P value** |
| Jaccard | Population | 0.966 | 0.050 | 2.230 | **0.001** |
|  | Sex | 0.619 | 0.032 | 1.430 | 0.058 |

| **Table S12. Sensitivity of within-individual gut microbiome turnover to rarefaction.** Linear model results comparing the magnitude of Jaccard dissimilarity between weaning and adult samples from the same mice (n = 44), using rarefied sequence counts. | | | |
| --- | --- | --- | --- |
| **Metric** | **Term** | **F** | **P value** |
| Jaccard | Population | 2.171 | 0.148 |
|  | Sex | 0.017 | 0.898 |

| **Table S13. Differential abundance of gut microbial amplicon sequence variants (ASVs) between populations and across development.** Significant ASV-level differences in relative abundance identified using MaAsLin3 mixed-effects models, comparing **(A)** Lab-like and Wild-like mice at weaning, **(B)** weaning and 11 months within Lab-like mice, **(C)** weaning and 11 months within Wild-like mice, and **(D)** developmental changes between populations (population × timepoint interaction). Models included population, timepoint, their interaction, sex, and sequencing depth as fixed effects, with mouse identity as a random effect. P values were adjusted for multiple testing using the Benjamini–Hochberg procedure, with q < 0.05 considered significant. Only significant ASV–contrast associations are shown (89 samples from 45 mice). | | | | | |
| --- | --- | --- | --- | --- | --- |
| **(A) Significant Population Differences at Weaning** | | | | | |
| **ASV** | **Genus** | **Estimate** | **SE** | **95% CI** | **q value** |
| ASV186 | Limosilactobacillus | -0.519 | 0.127 | [-0.768, -0.269] | <0.001 |
| ASV174 | Unassigned | -0.545 | 0.145 | [-0.830, -0.261] | 0.003 |
| ASV193 | Limosilactobacillus | -0.359 | 0.099 | [-0.554, -0.164] | 0.003 |
| ASV258 | Lactobacillus | -0.817 | 0.211 | [-1.230, -0.403] | 0.003 |
| ASV245 | Lactobacillus | -0.782 | 0.207 | [-1.187, -0.376] | 0.004 |
| ASV219 | Lactobacillus | -0.978 | 0.265 | [-1.497, -0.459] | 0.007 |
| ASV180 | Limosilactobacillus | -0.464 | 0.136 | [-0.731, -0.197] | 0.009 |
| ASV175 | Unassigned | -0.613 | 0.178 | [-0.962, -0.264] | 0.009 |
| ASV196 | Limosilactobacillus | -0.366 | 0.115 | [-0.591, -0.141] | 0.011 |
| ASV176 | HT002 | -0.505 | 0.157 | [-0.812, -0.198] | 0.013 |
| ASV181 | Limosilactobacillus | -0.457 | 0.143 | [-0.737, -0.177] | 0.013 |
| ASV184 | Lactobacillus | -0.688 | 0.207 | [-1.093, -0.283] | 0.013 |
| ASV199 | Lactobacillus | -0.745 | 0.224 | [-1.185, -0.305] | 0.013 |
| ASV206 | Lactobacillus | -0.830 | 0.248 | [-1.316, -0.344] | 0.013 |
| ASV216 | Lactobacillus | -0.776 | 0.232 | [-1.231, -0.321] | 0.013 |
| ASV173 | Limosilactobacillus | -0.508 | 0.162 | [-0.825, -0.191] | 0.014 |
| ASV237 | Lactobacillus | -0.977 | 0.294 | [-1.553, -0.402] | 0.014 |
| ASV221 | Lactobacillus | -0.953 | 0.288 | [-1.518, -0.389] | 0.014 |
| ASV224 | Lactobacillus | -0.655 | 0.205 | [-1.056, -0.253] | 0.014 |
| ASV207 | Lactobacillus | -0.752 | 0.249 | [-1.239, -0.265] | 0.026 |
| ASV203 | Lactobacillus | -0.666 | 0.224 | [-1.105, -0.227] | 0.027 |
| ASV213 | Lactobacillus | -0.751 | 0.256 | [-1.253, -0.249] | 0.035 |
| ASV209 | Lactobacillus | -0.793 | 0.273 | [-1.327, -0.259] | 0.038 |
| ASV212 | Lactobacillus | -0.617 | 0.219 | [-1.046, -0.187] | 0.040 |
| ASV210 | Lactobacillus | -0.719 | 0.256 | [-1.220, -0.217] | 0.047 |
| **(B) Significant Age-Related Changes in Lab-like** | | | | | |
| **ASV** | **Genus** | **Estimate** | **SE** | **95% CI** | **q value** |
| ASV72 | HT002 | 0.344 | 0.086 | [0.176, 0.511] | 0.003 |
| ASV67 | HT002 | 0.428 | 0.114 | [0.205, 0.651] | 0.007 |
| ASV63 | HT002 | 0.385 | 0.106 | [0.176, 0.593] | 0.009 |
| ASV83 | HT002 | 0.362 | 0.100 | [0.165, 0.559] | 0.009 |
| ASV171 | HT002 | 0.314 | 0.090 | [0.137, 0.491] | 0.012 |
| ASV59 | HT002 | 0.347 | 0.101 | [0.150, 0.545] | 0.013 |
| ASV73 | HT002 | 0.422 | 0.123 | [0.181, 0.663] | 0.013 |
| ASV180 | Limosilactobacillus | -0.523 | 0.131 | [-0.781, -0.266] | 0.014 |
| ASV18 | HT002 | 0.365 | 0.110 | [0.150, 0.581] | 0.014 |
| ASV184 | Lactobacillus | -0.728 | 0.192 | [-1.103, -0.352] | 0.015 |
| ASV193 | Limosilactobacillus | -0.388 | 0.094 | [-0.572, -0.203] | 0.015 |
| ASV56 | HT002 | 0.337 | 0.105 | [0.132, 0.542] | 0.017 |
| ASV78 | HT002 | 0.311 | 0.098 | [0.120, 0.503] | 0.019 |
| ASV71 | HT002 | 0.317 | 0.101 | [0.119, 0.515] | 0.021 |
| ASV139 | HT002 | 0.331 | 0.106 | [0.124, 0.539] | 0.022 |
| ASV64 | HT002 | 0.336 | 0.109 | [0.123, 0.549] | 0.025 |
| ASV14 | HT002 | 0.407 | 0.132 | [0.149, 0.665] | 0.026 |
| ASV117 | HT002 | 0.282 | 0.094 | [0.098, 0.466] | 0.029 |
| ASV183 | Lactobacillus | -0.641 | 0.191 | [-1.014, -0.267] | 0.046 |
| **(C) Significant Age-Related Changes in Wild-like** | | | | | |
| **ASV** | **Genus** | **Estimate** | **SE** | **95% CI** | **q value** |
| ASV351 | Unassigned | -0.413 | 0.000 | [-0.413, -0.413] | <0.001 |
| ASV403 | Lachnospiraceae NK4A136 group | -1.025 | 0.148 | [-1.314, -0.735] | <0.001 |
| ASV245 | Lactobacillus | 0.347 | 0.076 | [0.198, 0.496] | <0.001 |
| ASV316 | Lachnospiraceae NK4A136 group | -1.197 | 0.195 | [-1.578, -0.816] | <0.001 |
| ASV257 | Ligilactobacillus | -1.347 | 0.242 | [-1.820, -0.873] | <0.001 |
| ASV255 | Ligilactobacillus | -1.185 | 0.252 | [-1.679, -0.690] | 0.003 |
| ASV247 | Ligilactobacillus | -1.519 | 0.359 | [-2.223, -0.815] | 0.009 |
| ASV293 | HT002 | -0.473 | 0.105 | [-0.679, -0.268] | 0.029 |
| ASV229 | Ligilactobacillus | -0.983 | 0.270 | [-1.512, -0.454] | 0.038 |
| **(D) Significant Age-Related Changes that Differ by Population** | | | | | |
| **ASV** | **Genus** | **Estimate** | **SE** | **95% CI** | **q value** |
| ASV184 | Lactobacillus | 0.770 | 0.253 | [0.275, 1.265] | 0.014 |
| ASV206 | Lactobacillus | 1.099 | 0.361 | [0.391, 1.807] | 0.020 |
| ASV193 | Limosilactobacillus | 0.361 | 0.154 | [0.059, 0.664] | 0.035 |
| ASV199 | Lactobacillus | 0.921 | 0.340 | [0.254, 1.588] | 0.045 |

| **Table S14. Epigenetic-ageing rates and their variability in Lab-like and Wild-like wood mice. (A)** Descriptive statistics for individual epigenetic-ageing slopes, calculated as the change in predicted epigenetic age divided by the change in chronological age between weaning and 11 months. **(B)** Permutation test assessing differences in ageing-slope variability between populations, using absolute deviations from population medians and 4,999 permutations of population labels within sex groups. **(C)** Linear model testing the effects of population and sex on mean epigenetic-ageing slopes, with fixed-effect estimates, standard errors (SE), and 95% confidence intervals (CI). Analyses included 41 paired mice (20 Lab-like; 21 Wild-like). | | | | | | |
| --- | --- | --- | --- | --- | --- | --- |
| **A. Descriptive statistics for individual epigenetic-ageing slopes** | | | | | | |
| **Population** | **N** | **Mean** | **Median** | **SD** | **IQR** | **Range** |
| Lab-like | 20 | 0.974 | 0.972 | 0.061 | 0.073 | 0.863–1.099 |
| Wild-like | 21 | 0.949 | 0.960 | 0.105 | 0.146 | 0.683–1.117 |
| **B. Population difference in ageing-slope variability** | | | | | | |
| **N** | **t** | **Permutations** | **P value** |  |  |  |
| 41 | 2.15 | 4,999 | **0.025** |  |  |  |
| **C. Effects of population and sex on mean epigenetic-ageing slopes** | | | | | | |
| **Predictor** | **Estimate** | **SE** | **95% CI** | **P value** |  |  |
| Intercept | 0.971 | 0.018 | [0.933, 1.008] | **<0.001** |  |  |
| Population | -0.023 | 0.026 | [-0.075, 0.029] | 0.372 |  |  |
| Sex | -0.028 | 0.013 | [-0.054, -0.001] | **0.039** |  |  |

| **Table S15. Effects of population, timepoint, and sex on mean genome-wide DNA methylation from weaning to 11 months.** Mean methylation represents the average methylation level across 27,727 CpGs at each timepoint, allowing assessment of overall increases or decreases in methylation during development. Linear mixed-effects models tested whether these developmental changes differed between populations, accounting for sex and repeated measurements of 45 mice (86 samples; 21 Lab-like; 24 Wild-like). | | | | |
| --- | --- | --- | --- | --- |
| **Predictor** | **Estimate** | **SE** | **95% CI** | **P value** |
| (Intercept) | 0.5363 | 0.0014 | [0.5335, 0.5390] | **<0.001** |
| Population | -0.0004 | 0.0014 | [-0.0032, 0.0023] | 0.748 |
| Timepoint | -0.0010 | 0.0007 | [-0.0025, 0.0006] | 0.209 |
| Sex | 0.0034 | 0.0014 | [0.0007, 0.0062] | **0.016** |
| Population x Timepoint | 0.0021 | 0.0007 | [0.0006, 0.0036] | **0.008** |

| **Table S16. Population differences in mean and median absolute DNA methylation change from weaning to 11 months.** Mean and median absolute change quantify the extent of within-individual methylome reorganization across 27,727 CpGs, regardless of whether methylation increases or decreases. Linear models tested the effects of population and sex on the magnitude of DNA methylation change in 41 paired mice (20 Lab-like; 21 Wild-like). | | | | | |
| --- | --- | --- | --- | --- | --- |
| **Metric** | **Predictor** | **Estimate** | **SE** | **95% CI** | **P value** |
| Mean Absolute Beta Change | (Intercept) | 0.0396 | 0.0010 | [0.0375, 0.0416] | **<0.001** |
|  | Population | -0.0025 | 0.0010 | [-0.0045, -0.0005] | **0.015** |
|  | Sex | -0.0006 | 0.0010 | [-0.0027, 0.0014] | 0.521 |
| Median Absolute Beta Change | (Intercept) | 0.0221 | 0.0004 | [0.0213, 0.0230] | **<0.001** |
|  | Population | -0.0015 | 0.0004 | [-0.0024, -0.0006] | **0.001** |
|  | Sex | -0.0002 | 0.0004 | [-0.0011, 0.0007] | 0.593 |

| **Table S17. Effects of population, timepoint, and sex on genome-wide DNA methylation entropy.** Results from a linear mixed-effects model examining developmental changes in mean binary CpG methylation entropy. Entropy was calculated from methylation beta values across 27,727 CpGs, with higher values indicating a greater prevalence of intermediate methylation levels. The model included population, timepoint, their interaction, and sex as fixed effects, with mouse identity as a random intercept (45 mice; 86 samples). | | | | |
| --- | --- | --- | --- | --- |
| **Predictor** | **Estimate** | **SE** | **95% CI** | **P value** |
| (Intercept) | 0.6371 | 0.0008 | [0.6355, 0.6388] | **<0.001** |
| Population | -0.0016 | 0.0008 | [-0.0032, 0.0001] | 0.065 |
| Timepoint | 0.0017 | 0.0007 | [0.0003, 0.0030] | **0.015** |
| Sex | 0.0021 | 0.0008 | [0.0005, 0.0038] | **0.013** |
| Population x Timepoint | 0.0015 | 0.0007 | [0.0001, 0.0028] | **0.031** |

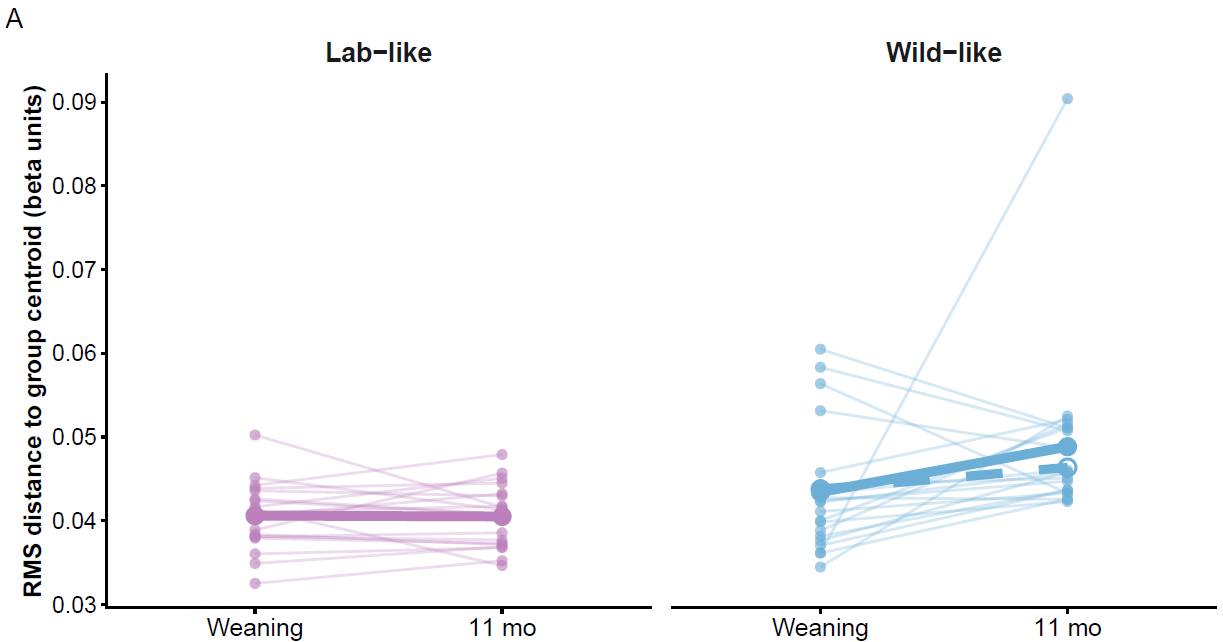

**Figure S4. Longitudinal changes in between-individual DNA methylation heterogeneity in Lab-like and Wild-like wood mice.** Root-mean-square (RMS) distance of each mouse's DNA methylation profile from its population- and timepoint-specific centroid across 27,727 CpGs at weaning and 11 months. Greater distances indicate greater differences in methylation patterns among individuals within a population. Thin lines connect repeated measurements from mice, while thick lines and points indicate population means. Analyses included 41 paired mice (20 Lab-like; 21 Wild-like). Dashed lines show the sensitivity analysis excluding B7 and recalculating centroids (40 mice).

| **Table S18. Effects of population, genomic region, and sex on directional DNA methylation changes from weaning to adulthood. (A)** Type III F tests from a linear mixed-effects model examining mean signed CpG methylation change across seven genomic regions. **(B)** Estimated population contrasts (Wild-like minus Lab-like) within each genomic region, with standard errors (SE) and 95% confidence intervals (CI). Positive estimates indicate greater net methylation gains in Wild-like mice. Models included population, genomic region, their interaction, and sex as fixed effects, with mouse identity as a random intercept and region-specific residual variances (41 paired mice; 27,727 CpGs). Estimates are expressed in methylation percentage points (pp). Significant P values (P < 0.05) are shown in bold. | | | | |
| --- | --- | --- | --- | --- |
| **A. Overall model effects** | | | | |
| **Predictor** | **Num. df** | **Den. df** | **F** | **P value** |
| Population | 1 | 38 | 12.03 | **0.001** |
| Genomic region | 6 | 234 | 28.09 | **<0.001** |
| Sex | 1 | 38 | 0.28 | 0.602 |
| Population × Region | 6 | 234 | 13.84 | **<0.001** |
| **B. Population contrasts within genomic regions** | | | | |
| **Genomic region** | **Estimate (pp)** | **SE** | **95% CI (pp)** | **P value** |
| Promoter | 0.827 | 0.291 | [0.237, 1.417] | **0.007** |
| 5′ UTR | 0.741 | 0.259 | [0.217, 1.265] | **0.007** |
| Exon | 0.212 | 0.249 | [-0.292, 0.716] | 0.399 |
| Intron | 1.410 | 0.322 | [0.758, 2.062] | **<0.001** |
| 3′ UTR | 0.388 | 0.255 | [-0.128, 0.905] | 0.136 |
| Downstream | 1.553 | 0.457 | [0.629, 2.478] | **0.002** |
| Intergenic | 1.104 | 0.344 | [0.408, 1.801] | **0.003** |

| **Table S19. Effects of population, genomic region, and sex on the magnitude of DNA methylation changes from weaning to adulthood. (A)** Type III F tests from a linear mixed-effects model examining mean absolute CpG methylation change across seven genomic regions. **(B)** Estimated population contrasts (Wild-like minus Lab-like) within each genomic region, with standard errors (SE) and 95% confidence intervals (CI). Positive estimates indicate greater methylation change in Wild-like mice, irrespective of the direction of change. Models included population, genomic region, their interaction, and sex as fixed effects, with mouse identity as a random intercept and region-specific residual variances (41 paired mice; 27,727 CpGs). Estimates are expressed in methylation percentage points (pp). Significant P values (P < 0.05) are shown in bold. | | | | |
| --- | --- | --- | --- | --- |
| **A. Overall model effects** | | | | |
| **Predictor** | **Num. df** | **Den. df** | **F** | **P value** |
| Population | 1 | 38 | 7.15 | **0.011** |
| Genomic region | 6 | 234 | 254.46 | **<0.001** |
| Sex | 1 | 38 | 1.22 | 0.276 |
| Population × Region | 6 | 234 | 2.49 | **0.023** |
| **B. Population contrasts within genomic regions** | | | | |
| **Genomic region** | **Estimate (pp)** | **SE** | **95% CI (pp)** | **P value** |
| Promoter | 0.385 | 0.196 | [-0.013, 0.782] | 0.058 |
| 5′ UTR | 0.465 | 0.169 | [0.124, 0.807] | **0.009** |
| Exon | 0.415 | 0.158 | [0.094, 0.735] | **0.013** |
| Intron | 0.714 | 0.211 | [0.286, 1.142] | **0.002** |
| 3′ UTR | 0.278 | 0.165 | [-0.056, 0.612] | 0.100 |
| Downstream | 0.305 | 0.287 | [-0.275, 0.886] | 0.294 |
| Intergenic | 0.540 | 0.213 | [0.109, 0.970] | **0.015** |

| **Table S20. Associations between microbiome change and mean absolute CpG methylation change.** Fixed-effect estimates from four linear models predicting mean absolute CpG methylation change from weaning to 11 months (41 paired mice; 27,727 CpGs). Each model includes the microbiome Δ metric, population, their interaction, and sex. Estimates and 95% CIs are in methylation beta-value units. Continuous microbiome Δ metrics were mean-centred. | | | | | |
| --- | --- | --- | --- | --- | --- |
| **Microbiome Δ Metric** | **Fixed effect** | **β** | **SE** | **95% CI** | **P value** |
| Δ Shannon | Intercept | 0.0384 | 0.0015 | [0.0353, 0.0415] | **<0.001** |
|  | Population | -0.0031 | 0.0011 | [-0.0052, -0.0009] | **0.007** |
|  | Microbiome Δ Metric | -0.0075 | 0.0061 | [-0.0199, 0.0048] | 0.224 |
|  | Sex | 0.0029 | 0.0023 | [-0.0016, 0.0075] | 0.201 |
|  | Population x Δ Metric | 0.0057 | 0.0059 | [-0.0062, 0.0176] | 0.340 |
| Δ Faith's PD | Intercept | 0.0385 | 0.0014 | [0.0356, 0.0414] | **<0.001** |
|  | Population | -0.0025 | 0.0010 | [-0.0045, -0.0005] | **0.016** |
|  | Microbiome Δ Metric | 0.0003 | 0.0007 | [-0.0012, 0.0017] | 0.731 |
|  | Sex | 0.0015 | 0.0019 | [-0.0025, 0.0054] | 0.459 |
|  | Population x Δ Metric | -0.0013 | 0.0007 | [-0.0028, 0.0002] | 0.080 |
| Δ Bray–Curtis | Intercept | 0.0390 | 0.0015 | [0.0359, 0.0420] | **<0.001** |
|  | Population | -0.0025 | 0.0010 | [-0.0046, -0.0004] | **0.019** |
|  | Microbiome Δ Metric | 0.0018 | 0.0081 | [-0.0147, 0.0183] | 0.823 |
|  | Sex | 0.0012 | 0.0021 | [-0.0030, 0.0054] | 0.566 |
|  | Population x Δ Metric | 0.0005 | 0.0080 | [-0.0157, 0.0168] | 0.948 |
| Δ Jaccard | Intercept | 0.0388 | 0.0015 | [0.0358, 0.0418] | **<0.001** |
|  | Population | -0.0023 | 0.0010 | [-0.0045, -0.0002] | **0.031** |
|  | Microbiome Δ Metric | 0.0046 | 0.0067 | [-0.0090, 0.0182] | 0.498 |
|  | Sex | 0.0012 | 0.0020 | [-0.0029, 0.0053] | 0.563 |
|  | Population x Δ Metric | -0.0043 | 0.0067 | [-0.0179, 0.0094] | 0.529 |

| **Table S21. Associations between gut microbiome characteristics and adult epigenetic age acceleration in wood mice.** Full fixed-effect results from separate linear models examining whether gut microbial diversity or community composition at weaning or 11 months predicts adult epigenetic age acceleration (EAA). Microbial diversity was measured using **(A)** Shannon diversity and **(B)** Faith's phylogenetic diversity, while community composition was represented by the first two principal coordinates (PC1 and PC2) of **(C)** Bray–Curtis and **(D)** Jaccard dissimilarities. All models included population, sex, and weaning EAA, as well as interactions between population and microbiome predictors. Analyses included 41 paired mice (20 Lab-like; 21 Wild-like). Alpha-diversity predictors were mean-centred. Regression coefficients (β) and 95% confidence intervals (CI) are expressed in days of adult EAA per unit change in the predictor. | | | | | |
| --- | --- | --- | --- | --- | --- |
| **(A) Shannon Alpha Diversity** | | | | | |
| **Model** | **Fixed effect** | **β** | **SE** | **95% CI** | **P value** |
| Weaning | Intercept | -5.365 | 5.390 | [-16.308, 5.577] | 0.326 |
|  | Population | 2.705 | 3.400 | [-4.197, 9.607] | 0.432 |
|  | Microbiome | -10.662 | 26.938 | [-65.350, 44.026] | 0.695 |
|  | Sex | 9.843 | 7.777 | [-5.945, 25.631] | 0.214 |
|  | Weaning EAA | -0.033 | 0.377 | [-0.800, 0.733] | 0.930 |
|  | Population x Microbiome | 42.606 | 26.000 | [-10.176, 95.388] | 0.110 |
| 11 months | Intercept | -9.553 | 5.456 | [-20.630, 1.525] | 0.089 |
|  | Population | 4.287 | 4.253 | [-4.347, 12.920] | 0.320 |
|  | Microbiome | 24.411 | 35.182 | [-47.012, 95.834] | 0.492 |
|  | Sex | 12.584 | 7.120 | [-1.870, 27.038] | 0.086 |
|  | Weaning EAA | -0.107 | 0.375 | [-0.869, 0.654] | 0.777 |
|  | Population x Microbiome | -38.655 | 34.870 | [-109.445, 32.135] | 0.275 |
| **(B) Faith’s Phylogenetic Alpha Diversity** | | | | | |
| **Model** | **Fixed effect** | **β** | **SE** | **95% CI** | **P value** |
| Weaning | Intercept | -7.469 | 5.138 | [-17.900, 2.962] | 0.155 |
|  | Population | 2.129 | 3.488 | [-4.952, 9.209] | 0.546 |
|  | Microbiome | 2.687 | 4.078 | [-5.592, 10.966] | 0.514 |
|  | Sex | 15.378 | 7.003 | [1.162, 29.594] | **0.035** |
|  | Weaning EAA | -0.149 | 0.394 | [-0.949, 0.650] | 0.707 |
|  | Population x Microbiome | -5.180 | 3.994 | [-13.289, 2.929] | 0.203 |
| 11 months | Intercept | -7.215 | 5.107 | [-17.583, 3.154] | 0.167 |
|  | Population | 2.413 | 3.442 | [-4.574, 9.400] | 0.488 |
|  | Microbiome | -5.170 | 3.755 | [-12.794, 2.453] | 0.177 |
|  | Sex | 12.975 | 7.017 | [-1.271, 27.221] | 0.073 |
|  | Weaning EAA | 0.016 | 0.381 | [-0.759, 0.790] | 0.968 |
|  | Population x Microbiome | -1.785 | 3.630 | [-9.155, 5.586] | 0.626 |
| **(C) Bray-Curtis Beta Diversity** | | | | | |
| **Model** | **Fixed effect** | **β** | **SE** | **95% CI** | **P value** |
| Weaning | Intercept | -9.678 | 7.098 | [-24.120, 4.763] | 0.182 |
|  | Population | 6.214 | 6.518 | [-7.047, 19.476] | 0.347 |
|  | PC1 | -11.423 | 28.224 | [-68.845, 45.998] | 0.688 |
|  | PC2 | 39.525 | 60.332 | [-83.223, 162.272] | 0.517 |
|  | Sex | 13.475 | 7.436 | [-1.654, 28.605] | 0.079 |
|  | Weaning EAA | -0.091 | 0.377 | [-0.858, 0.676] | 0.811 |
|  | Population × PC1 | 1.249 | 26.928 | [-53.536, 56.034] | 0.963 |
|  | Population × PC2 | -26.848 | 61.111 | [-151.178, 97.483] | 0.663 |
| 11 months | Intercept | -8.888 | 8.428 | [-26.036, 8.259] | 0.299 |
|  | Population | 7.638 | 7.060 | [-6.726, 22.001] | 0.287 |
|  | PC1 | 31.020 | 101.834 | [-176.163, 238.204] | 0.763 |
|  | PC2 | -124.070 | 48.124 | [-221.978, -26.162] | **0.015** |
|  | Sex | 18.908 | 6.811 | [5.051, 32.765] | **0.009** |
|  | Weaning EAA | -0.177 | 0.360 | [-0.909, 0.554] | 0.625 |
|  | Population × PC1 | 44.125 | 103.077 | [-165.587, 253.837] | 0.671 |
|  | Population × PC2 | 67.460 | 47.739 | [-29.665, 164.585] | 0.167 |
| **(D) Jaccard Beta Diversity** | | | | | |
| **Model** | **Fixed effect** | **β** | **SE** | **95% CI** | **P value** |
| Weaning | Intercept | -9.757 | 6.704 | [-23.397, 3.883] | 0.155 |
|  | Population | 3.107 | 5.791 | [-8.676, 14.890] | 0.595 |
|  | PC1 | -14.617 | 43.379 | [-102.871, 73.637] | 0.738 |
|  | PC2 | -9.820 | 33.420 | [-77.813, 58.174] | 0.771 |
|  | Sex | 13.885 | 7.136 | [-0.634, 28.405] | 0.060 |
|  | Weaning EAA | -0.096 | 0.392 | [-0.894, 0.702] | 0.809 |
|  | Population × PC1 | 28.069 | 43.542 | [-60.518, 116.656] | 0.524 |
|  | Population × PC2 | -0.431 | 32.600 | [-66.756, 65.895] | 0.990 |
| 11 months | Intercept | 0.846 | 10.357 | [-20.225, 21.917] | 0.935 |
|  | Population | 13.808 | 9.659 | [-5.844, 33.459] | 0.162 |
|  | PC1 | 76.146 | 87.289 | [-101.445, 253.738] | 0.389 |
|  | PC2 | -42.872 | 55.192 | [-155.161, 69.417] | 0.443 |
|  | Sex | 9.103 | 7.549 | [-6.257, 24.462] | 0.236 |
|  | Weaning EAA | -0.034 | 0.381 | [-0.809, 0.740] | 0.929 |
|  | Population × PC1 | 68.071 | 86.422 | [-107.757, 243.898] | 0.437 |
|  | Population × PC2 | 31.254 | 53.160 | [-76.901, 139.409] | 0.561 |
